# Genomic and Proteomic Landscape of *dksA* Mutants Reveals a Vital Link Between Trans-Translation and Transcription Processivity

**DOI:** 10.64898/2026.12.02.770818

**Authors:** Lucas M. Onder, Arunima Kalita, Bin Wang, Jeremy W. Schroeder, Danny K. Fung, Samantha Du, Lingjun Li, Yan Zhang, Jue D. Wang

**Author notes:** These authors contributed equally (Lucas M. Onder, Arunima Kalita, Bin Wang).

## Abstract

The fitness of an organism depends on the coordinated activities of transcription, replication, and translation. The transcription factor DksA regulates gene expression during starvation; however, its role during growth under nutrient-rich conditions remains poorly understood. We performed a Tn-seq screen in *Escherichia coli* to identify genetic interactions with *dksA* and found connections to genes involved in genome maintenance, transcription elongation, protein quality control, and envelope integrity, consistent with previous findings that DksA prevents replication-transcription conflicts and promotes gene expression fidelity. Strikingly, we observed synthetic sickness between *dksA* and trans-translation ribosome rescue genes, accompanied by a marked increase in polypeptides carrying the SsrA degradation tag in the *dksA* mutant. Proteomic analyses identified 176 distinct SsrA-tagged substrates, with tagging occurring at both stop and nonstop codons. In the *dksA* mutant, a recurrent GCUGGC mRNA motif was significantly enriched upstream of SsrA-tagging sites. Potassium permanganate probing revealed enhanced RNA polymerase pausing at this motif. Together, these findings support a model in which loss of DksA promotes the formation of paused or backtracked transcription elongation complexes at GCUGGC motifs. Premature dissociation of these complexes generates truncated transcripts that stall ribosomes, requiring trans-translation to rescue the stalled ribosomes and tag incomplete polypeptides for degradation. Our results identify DksA as a key factor coordinating transcription elongation with translational quality control during bacterial growth.

**Significance Statement:** Faithful gene expression depends on quality control at every step, yet how defects in transcription are handled by the translation machinery is poorly understood. In nutrient-rich conditions, bacteria lacking either DksA, an RNA polymerase-binding protein, or trans-translation, the pathway that rescues stalled ribosomes, grow normally, but cells lacking both cannot, revealing that each backs up the other. Profiling the polypeptides tagged by trans-translation across the proteome showed that, without DksA, tagging rises on proteins whose genes share an upstream GCTGGC sequence, where RNA polymerase stalls more and makes incomplete transcripts. These findings suggest that DksA keeps transcription on track, whereas trans-translation clears the consequences when it fails, linking quality control of the transcriptome and proteome.

## Introduction

Living systems faithfully duplicate and process genetic information through macromolecular machines such as replisomes, transcription complexes, and ribosomes. In bacteria, replication, transcription, and translation occur concurrently and therefore require tight coordination. Failure to coordinate these processes can generate physical conflicts, such as encounters between replication and transcription on the same DNA template, leading to incomplete replication, mutagenesis, and compromised genome integrity(1–3).

The transcription factor DksA is a crucial player in preventing replication-transcription conflicts under stress conditions including amino acid starvation and DNA damage(4–7). Originally identified in the bacterium *E. coli* as a multicopy suppressor of *dnaK* mutant(8), DksA was subsequently shown to bind to the secondary channel of RNA polymerase (RNAP) and regulate transcription synergistically with the alarmone (p)ppGpp(9–12). DksA/(p)ppGpp can downregulate or upregulate transcription in a promoter-dependent manner(9, 12). In addition to transcription initiation, DksA also influences transcription elongation by affecting transcription pausing, preventing backtracking, and maintaining transcription fidelity(13–16). Structural and biochemical studies suggest that DksA adopts distinct binding modes during the transcription cycle, including elongation-compatible conformations that may allow it to directly regulate transcription processivity and suppress pathological pausing(17). DksA’s significance extends beyond *E. coli*, as it is essential for various adaptive processes in different bacterial species, including host entry, colonization, survival, virulence, and tolerance to oxidative, osmotic, and copper stresses(18–22).

In contrast to starvation conditions which accumulate high (p)ppGpp levels, DksA’s function during growth in nutrient-replete media with low levels of (p)ppGpp remains poorly understood. DksA has been shown to function independently of, and sometimes contrasting with, those of (p)ppGpp(5, 23–25). Furthermore, *dksA* mutant displays a modest but significant elevation of the SOS response during growth in rich media, suggesting DNA damage(5).

Here we comprehensively evaluate the physiological role of *dksA* in *E. coli* grown in rich media by performing a transposon-insertion sequencing (Tn-seq) screen (26) to document genes with strong genetic interactions with *dksA*. Our analysis revealed genetic interactions between *dksA* and genes involved in chromosome integrity, transcription elongation, protein quality control, and cell envelope integrity. Of particular interest are the notable synthetic interactions between *dksA* and the trans-translation protein quality control pathway. Trans-translation rescues stalled ribosomes on mRNA lacking stop codons and recycles defective polypeptides(27–29). It involves tmRNA, which serves both as a tRNA and as an mRNA to introduce a polypeptide sequence (AANDENYALAA) known as the SsrA tag to the polypeptide chain on the stalled ribosome, followed by a stop codon to release the ribosome. The SsrA-tag can be recognized by the AAA+ ATPase ClpX, leading to degradation of the nascent polypeptides by the peptidase ClpP(30). The ClpXP protease, along with the specificity-enhancing factor SspB, forms a degradation machinery, eliminating SsrA-tagged defective polypeptides from the cellular milieu(31), thus fulfilling protein quality control functions.

We found that SsrA-tagging was strongly elevated in Δ*dksA* mutant, suggesting impaired translation elongation and increased reliance on tmRNA-mediated ribosome rescue. To identify the affected proteins, we performed LC-MS–based proteomic analysis of SsrA-tagged polypeptides in wild-type and Δ*dksA* cells. Bioinformatic analysis of ∼200 tagged peptides revealed a striking enrichment of the transcriptional pause hotspot sequence GCTGGC near trans-translation target sites. Primer-extension assays detected strong transcriptional pausing at GCTGGC motifs upstream of SsrA-tagged regions in Δ*dksA* cells, consistent with the accumulation of paused transcription elongation complexes. Together, these findings support a model in which DksA suppresses transcriptional pausing or backtracking to promote translation processivity and proteome integrity, with trans-translation serving as a fail-safe pathway when this function is compromised.

## Results

### Transposon-sequencing (Tn-seq) screen identifies genes with synergistic interactions with *dksA*

The transcription factor DksA is required for *E. coli* to grow in amino acid-limited media, but Δ*dksA* cells grow similarly to wild-type cells in rich medium (Fig. 1A-C). This phenotype has generally been interpreted as evidence that DksA is dispensable under nutrient-replete conditions. An alternative explanation is that the physiological consequences of DksA’s absence are mitigated by genetically interacting pathways. To distinguish between these possibilities, we performed a Tn-seq screen in wild-type and Δ*dksA* strains (Fig. 1D). Transposon libraries comprising approximately 100,000 independent insertion sites were generated in each background, propagated in LB medium, and subjected to high-throughput sequencing to quantify insertion frequencies. Comparative analysis identified hundreds of genes exhibiting significant genetic interactions with *dksA* (Table S1)(26). Among these genes, 50 genes displayed strong synergistic interactions, characterized by more than 4-fold depletion of transposon insertions in Δ*dksA* relative to wild type (Table S2, Fig. 1E). These genes were enriched for functions involved in chromosome organization and cell division, transcription elongation, protein quality control, and cell envelope biogenesis and transport (Table 1), indicating that DksA function is embedded within a broader network of pathways that promote cellular fitness under nutrient-rich conditions.

**Figure 1.**
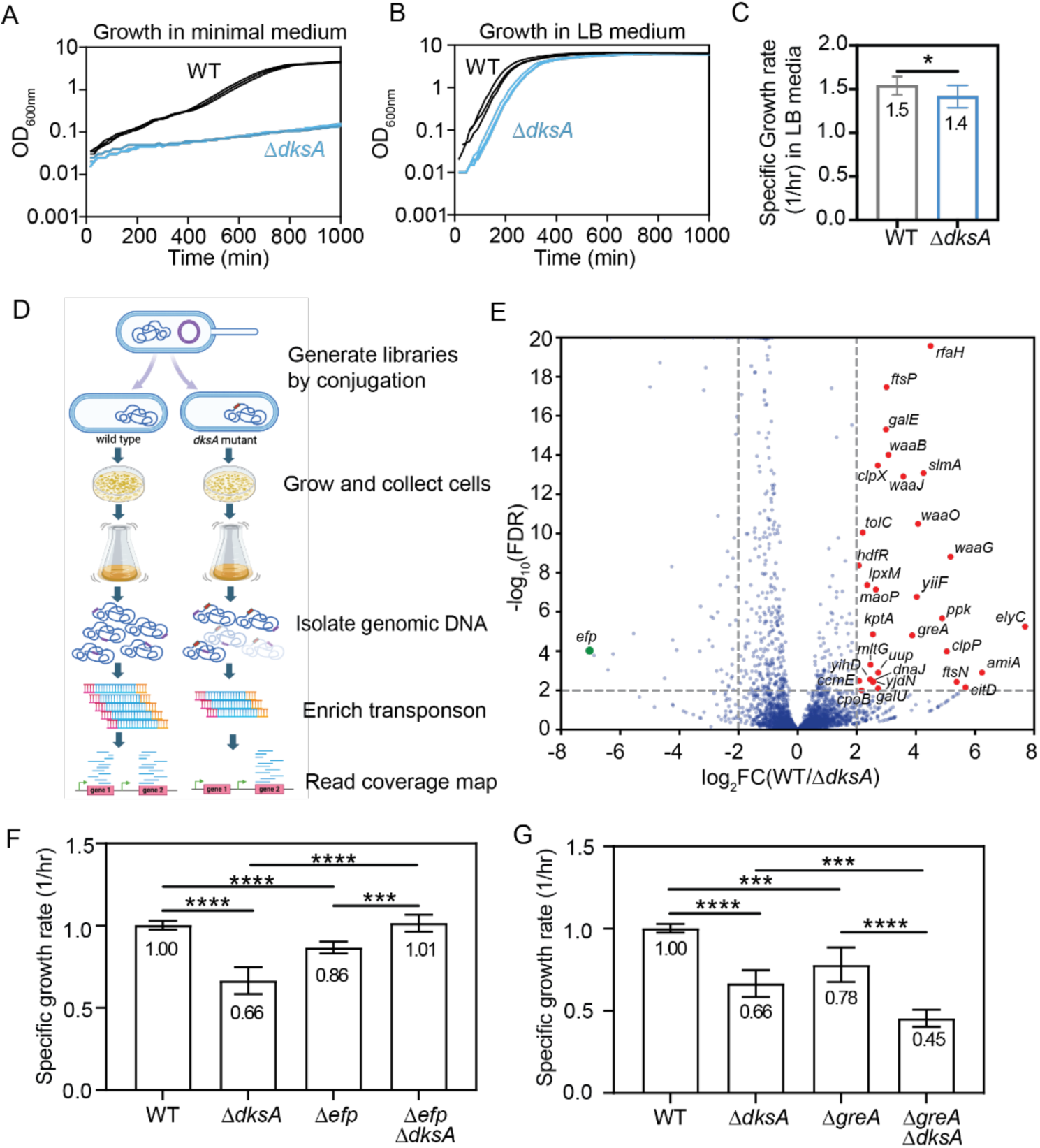
Transposon-sequencing screen identifies genetic interactions with *dksA* in LB medium. (A–C) Growth curves of WT and Δ*dksA* cells in minimal medium (A) and LB medium (B), with corresponding specific growth rate in LB medium shown in (C). Error bars indicate the standard deviation from at least three biological replicates. (D) Schematic overview of the Tn-seq screen performed in WT and Δ*dksA* backgrounds. Changes in transposon insertion read coverage between strains, illustrated by e.g. gene 1, indicate potential genetic interactions. (E) Volcano plot comparing gene-level Tn-seq read abundance between WT and Δ*dksA* cells. Values of −log_10_(FDR) greater than 20 were capped at 20 for visualization. Genes showing synthetic interactions with *dksA* are highlighted in red and labeled, whereas *efp* showing suppressive interactions is highlighted in green. Thresholds used for hit identification were |log_2_ fold change| > 2 and p-value < 0.01. (F–G) Growth rates of WT, Δ*dksA*, Δ*efp*, Δ*efp* Δ*dksA*, Δ*greA*, and Δ*greA* Δ*dksA* strains grown in MOPS-casamino acids–glycerol medium. Growth curves used to calculate growth rates are shown in Figure S1. Specific growth rate μ was calculated using the standard equation μ = ln2/td, where td is the doubling time. Data are presented as the mean ± 95% confidence interval (CI) from three independent biological replicates (n = 3). ****: p < 0.0001, ***: p < 0.001, *: p<0.05 (unpaired Student’s t test).

**Table 1.** Top Tn-seq hits for synergistic genetic interaction* with *dksA*.

|  |  |
|---|---|
| Genome maintenance & cytokinesis | *uup, recT, maoP, hdfR, slmA, amiA, ftsN, ftsP, cpoB* |
| Transcription elongation | *greA, rfaH* |
| Protein quality control | *clpX, clpP, dnaJ, ppk, sspA<sup>a</sup>, ssrA<sup>a</sup>* |
| Cell envelope and transport (LPS core synthesis) | *(waaG, waaO, waaJ, waaB, waaf, rfaD, rfaE<sup>a</sup>, rfaH, galE, galU, lpxM, wcaD), elyC, tatA, tolC, mltG* |
| Other processes | *citD, kptA, adiY, chaC, glyA, ccmE, proQ, citE* |
| Uncharacterized functions | *yiiF, yjhV, yjdN, yecR* |

\* Genes with log<sub>2</sub>FC (WT/ Δ*dksA*)> 2 and adjusted p-value < 0.05 are listed.
<sup>a</sup> Low confidence due to low Tn-seq read counts.

We also identified a similar number of antagonistic (buffering) genetic interactions, characterized by an enrichment of transposon insertions in Δ*dksA* relative to wild-type cells. However, increased insertion frequencies in the mutant background can be confounded by second-site suppressor mutations that compensate for the loss of *dksA* and improve cellular fitness. Such suppressors may make insertions appear beneficial, creating an apparent buffering interaction even when the underlying genetic relationship is not genuinely protective. To minimize this confounding factor, we focused primarily on synergistic interactions in this study.

Nevertheless, we experimentally validated one buffering interaction involving *efp*, which encodes elongation factor P (EF-P). EF-P promotes translation elongation by preventing ribosome stalling at proline-rich sequences(32). In the Tn-seq screen, *efp* exhibited a strong buffering interaction with *dksA* (log₂ fold change = −7; Fig. 1E, Table S1). Growth analyses confirmed that the Δ*dksA*Δ*efp* double mutant grew faster than either the Δ*dksA* or Δ*efp* single mutant (Table 2, Fig. 1F). This result validates *efp* as a *bona fide* genetic buffering partner of *dksA*.

**Table 2:** Doubling time and growth rates of bacterial strains in MOPS and LB media. Doubling times (min) and specific growth rates (h⁻¹) are reported as mean ± 95% confidence interval for the indicated strains grown in MOPS medium supplemented with 0.4% glycerol and 0.4% casamino acids or in LB medium. Specific growth rates (μ) were calculated from doubling times according to μ = ln(2)/doubling time, with doubling time expressed in hours.

| **Strain** | **Doubling time, MOPS (min)** | **Doubling time, LB (min)** | **Growth rate, MOPS (h<sup>−1</sup>)** | **Growth rate, LB (h<sup>−1</sup>)** |
|---|---|---|---|---|
| WT | 41.5 ± 1.1 | 26.7 ± 0.8 | 1.002 ± 0.027 | 1.56 ± 0.05 |
| Δ*dksA* | 63 ± 8 | 28.5 ± 1.1 | 0.66 ± 0.09 | 1.46 ± 0.06 |
| WT + SsrA-His<sub>6</sub> tag | 63.7 ± 0.4 | 33.9 ± 0.7 | 0.653 ± 0.004 | 1.23 ± 0.02 |
| Δ*dksA* + SsrA-His<sub>6</sub> tag | 117 ± 4 | 37.0 ± 0.7 | 0.36 ± 0.01 | 1.12 ± 0.02 |
| Δ*efp* | 48 ± 2 | 44 ± 2 | 0.86 ± 0.04 | 0.94 ± 0.07 |
| Δ*greA* | 54 ± 8 | 29.9 ± 0.4 | 0.8 ± 0.1 | 1.39 ± 0.02 |
| Δ*clpP* | 42.8 ± 0.2 | 28.1 ± 0.5 | 0.97 ± 0.00 | 1.48 ± 0.02 |
| Δ*clpX* | 40.1 ± 1.0 | 28.8 ± 0.3 | 1.04 ± 0.02 | 1.44 ± 0.01 |
| Δ*ssrA* | 47.1 ± 1.8 | 32.0 ± 1.7 | 0.88 ± 0.03 | 1.30 ± 0.07 |
| Δ*efp* Δ*dksA* | 41 ± 2 | 42.3 ± 1.6 | 1.02 ± 0.05 | 1.01 ± 0.05 |
| Δ*greA* Δ*dksA* | 92 ± 10 | 37.6 ± 0.9 | 0.46 ± 0.06 | 1.10 ± 0.03 |
| Δ*clpP* Δ*dksA* | 90 ± 14 | 33.0 ± 0.8 | 0.47 ± 0.08 | 1.26 ± 0.03 |
| Δ*clpX* Δ*dksA* | 198 ± 83 | 34.0 ± 1.1 | 0.22 ± 0.09 | 1.23 ± 0.04 |
| Δ*ssrA* Δ*dksA* | 193 ± 65 | 35.1 ± 1.4 | 0.22 ± 0.07 | 1.18 ± 0.05 |

### *dksA* displays synergistic interactions with transcription elongation, genome–cell cycle coordination, and cell envelope genes

Although DksA is best characterized as a transcription initiation factor, the transcription-related genes exhibiting synthetic interactions with *dksA* are involved in transcription elongation. Most notably, *greA*, which encodes a transcription elongation factor that rescues backtracked RNAP (33, 34), displayed a log_2_FC of 3.88, corresponding to ∼14-fold depletion of transposon insertions in Δ*dksA* relative to wild-type cells. During transcriptional backtracking, RNAP moves backward along the DNA template, displacing the RNA 3′ end from the active site into the secondary channel. This displacement prevents formation of a catalytically competent substrate configuration, thereby stalling the transcription complex. Preventing backtracking or resolving backtracked complexes through factors such as GreA is therefore critical, as deeply backtracked complexes impede transcription elongation, compromise gene expression, and present physical barriers to DNA replication (35). Consistent with this genetic interaction, the Δ*dksA*Δ*greA* double mutant exhibited a greater growth defect than expected from the combined independent effects of the two single mutants (Fig 1G, Table 2). Similarly, *rfaH*, encoding a transcription antitermination factor RfaH, displayed a log_2_FC of 4.49, corresponding to >20-fold depletion of transposon insertions in Δ*dksA* relative to wild-type cells.

We also identified strong hits functioning in genome–cell cycle coordination (Table 1). The gene *uup* encodes an ABC protein important for DNA repair and resolution of recombination intermediate (36, 37). The *rac* prophage gene *recT* is involved in homologous recombination(38). In addition to DNA repair pathways, we identified genes involved in chromosome organization: *maoP* encodes the <u>ma</u>crodomain <u>O</u>ri <u>p</u>rotein that binds to and organize the *E. coli* Ori macrodomain located near the origin of replication(39), and *hdfR* encodes its transcription activator(40). *slmA* encodes a nucleoid occlusion factor that binds to the nucleoid and serves as a cell division inhibitor to prevent inappropriate cell division over unsegregated chromosomes(41). In addition to *slmA*, we also identified other cell division genes, including *amiA*, *ftsP, ftsN,* and *cpoB* (Table 1, Table S2), in agreement with the role of DksA plays in regulating cell division(42).

Among the genes with the strongest synergistic interactions with *dksA*, *waaG, waaO, waaJ, waaB, rfaD, rfaH* are all involved in synthesizing the lipopolysaccharide (LPS) core of *E. coli*. These genes are located across different operons, thereby minimizing the likelihood of polar effects as the major cause of the observed genetic interactions. Additionally, *lpxM*, which encodes a Lipid A biosynthesis myristoyltransferase involved in LPS modification(43), exhibits a strong genetic interaction with *dksA*. The genes *galE* and *galU*, encoding enzymes responsible for synthesizing the LPS substrates UDP-glucose and UDP-galactose, respectively, are also strong hits in the Tn-seq screen. These results suggest a strong general functional interaction between *dksA* and the LPS core biosynthesis pathway.

In addition to LPS-related genes, we identified genes that encode key factors in cell envelope integrity and transport: *elyC*, encoding an envelope biogenesis factor; *tatA*, encoding the TatA protein translocation system; and *tolC*, encoding the outer membrane channel protein implicated in efflux of multiple drugs. Surprisingly, the genes encoding the Tol-Pal proteins, *tolA, tolB* and *tolR*, exhibit pronounced over-representation of transposon insertions in *dksA* mutants, indicating their potential buffering or epistatic genetic interactions with *dksA*.

### Genetic interactions between *dksA* and protein quality control pathways

Other top Tn-seq hits were mapped to protein quality control pathways. These include *dnaJ* (log_2_FC = 2.56) and *ppk* (log_2_FC = 4.89), two genes in the molecular chaperone network. *dnaJ* encodes the DnaJ, a co-chaperone of the essential molecular chaperone DnaK. This reminisces previous observations indicating that *dksA* is a multi-copy suppressor of *dnaKJ* and that DksA protein interacts with DnaJ during oxidative stress(8, 44). The gene *ppk* encodes a polyphosphate kinase which produces polyphosphate, a primordial molecular chaperone whose accumulation in *E. coli* is controlled by DksA(45, 46).

Interestingly, several components of the trans-translation protein quality control pathway (Fig. 2A) exhibited strong synthetic interactions with *dksA*. In the Tn-seq screen, *clpP* (log_2_FC = 5.04) and *clpX* (log_2_FC = 2.71), which encode the proteolytic core and unfoldase components of the ClpXP protease, showed markedly reduced transposon insertion frequencies in the Δ*dksA* background relative to wild-type (Fig. 2B). Although *sspB* did not meet our arbitrary log2 fold-change cutoff of 2, it was significantly depleted in the Δ*dksA* background (observed log2FC = 1.49 corresponding to 2.8-fold of depletion, FDR = 0.02), suggesting a synergistic genetic interaction. *ssrA* and *smpB* could not be evaluated statistically because of insufficient transposon coverage. We therefore examined these genes using targeted genetic approaches, constructing double mutants and comparing their fitness to that of the corresponding single mutants to assess genetic interactions.

**Figure 2.**
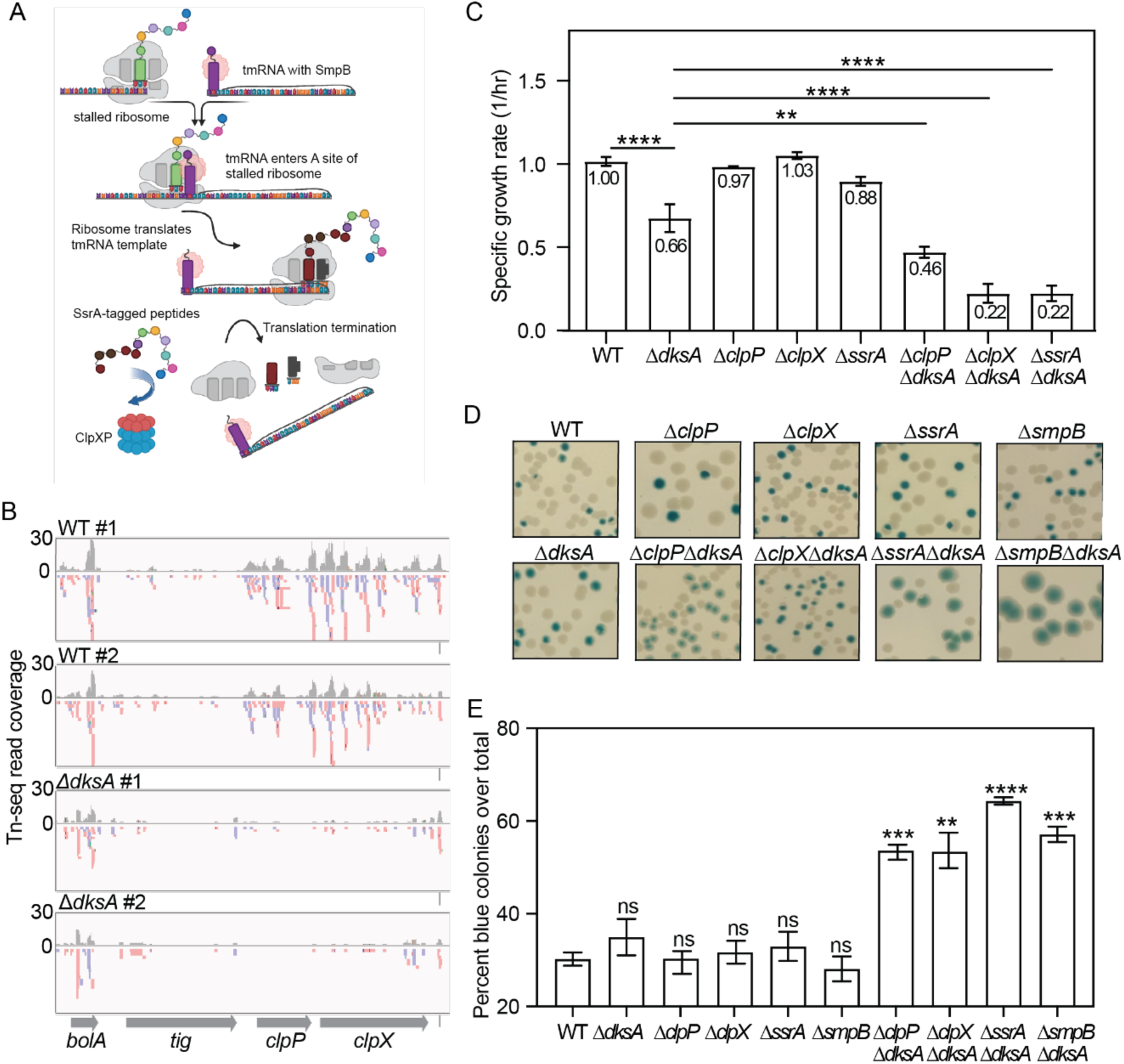
Δ*dksA* cells show synthetic genetic interactions with trans-translation pathway. (A) Schematic overview of the trans-translation pathway. (B) Tn-seq insertion profile at the *clpXP* locus. Upper panel showed read coverage at different genome locations and lower panel showed Tn-seq reads alignment (pink: reads mapped to positive strand of genome; blue: reads mapped to negative strand of genome). (C) Growth rates of WT, Δ*dksA*, Δ*clpP*, Δ*clpX,* and Δ*ssrA* single and double mutants in MOPS-casamino acids-glycerol medium. Growth curves used to calculate growth rates are shown in Figure S2. Specific growth rate μ was calculated using the standard equation μ = ln2/td, where td is the doubling time. Data are presented as the mean ± 95% confidence interval (CI) from three independent biological replicates (n = 3). (D) Representative images of blue-white colony sectoring assay of WT, Δ*dksA*, Δ*clpP*, Δ*clpX*, Δ*ssrA*, and Δ*smpB* single and double mutants grew in MOPS-casamino acids-glycerol medium. Blue colonies indicate maintenance of the *dksA* expression from the unstable mini-F plasmid pRC7. (E) Quantification of blue colonies frequencies (percent of blue vs total colonies) from the assay in (D). Data represents mean with standard deviation from three biological replicates (>200 colonies per strain per replicate). Statistical analysis was done by comparing individual mutants to WT. ns: not significant (p >0.05), **: p <0.01, ***: p < 0.001, ****: p < 0.0001 (unpaired Student’s t test).

We first compared the growth rates of Δ*dksA,* Δ*clpX,* Δ*clpP* and their double mutants (Table 2, Fig. 2C). Consistent with the Tn-seq results, Δ*dksA*Δ*clpP* and Δ*dksA*Δ*clpX* double mutants exhibited growth defects that were substantially more severe than expected under a multiplicative model of independent fitness effects, yielding interaction scores (ε) of −0.18 and −0.48, respectively (ε values were calculated from the data presented in Table 2). To determine whether this interaction extends to other components of the trans-translation pathway, we constructed a tmRNA (*ssrA*) deletion mutant. The Δ*dksA*Δ*ssrA* double mutant also exhibited a strong synthetic growth defect (Table 2, Fig. 2C, -0.37). We further attempted to generate a Δ*dksA*Δ*smpB* double mutant. However, this strain grew poorly and rapidly accumulated suppressor mutations, precluding reliable phenotypic analysis.

To assess genetic interactions more comprehensively, we examined the dependence of these strains on *dksA* expression from the unstable mini-F plasmid pRC7(47). This plasmid also carries *lacZ*, allowing plasmid retention to be monitored by blue-white screening on X-gal plates (Fig. 2D, E). In wild-type, Δ*dksA*, Δ*clpP*, Δ*clpX*, Δ*ssrA*, and Δ*smpB* strains, frequent plasmid loss resulted in white or sectored colonies, indicating that maintenance of the plasmid-borne *dksA* allele conferred little selective advantage under these conditions. In contrast, plasmid loss was strongly reduced in Δ*dksA*Δ*clpP*, Δ*dksA*Δ*clpX*, Δ*dksA*Δ*ssrA*, and Δ*dksA*Δ*smpB* double mutants, indicating that continued *dksA* expression becomes important when trans-translation or associated protein quality-control functions are compromised. Together, these data demonstrate strong genetic interactions between *dksA* and the trans-translation quality-control pathway, even during growth in rich medium.

### Δ*dksA* cells have increased levels of SsrA-Tagged polypeptides

*dksA*’s genetic interactions with *clpX, clpP*, *smpB,* and *ssrA* suggest that loss of *dksA* increases cellular dependence on trans-translation for viability. ClpXP degrades incompletely translated polypeptides tagged by SsrA when rescuing ribosomes stalled at the 3’ end of non-stop mRNA. Therefore, we compared ribosome rescue levels in wild-type and the Δ*dksA* mutant. Ribosome rescue systems, including trans-translation and alternative ribosome rescue factors (Arfs)(48), are expected to be upregulated in response to systemic ribosome stalling. Reanalyzing our previous transcriptomic data(5), we observed a significant increase in *arfA* transcripts in the *dksA* mutant compared to wild-type cells during the stringent response (Fig. 3A), indicating elevated ribosome stalling in the absence of *dksA*.

**Figure 3.**
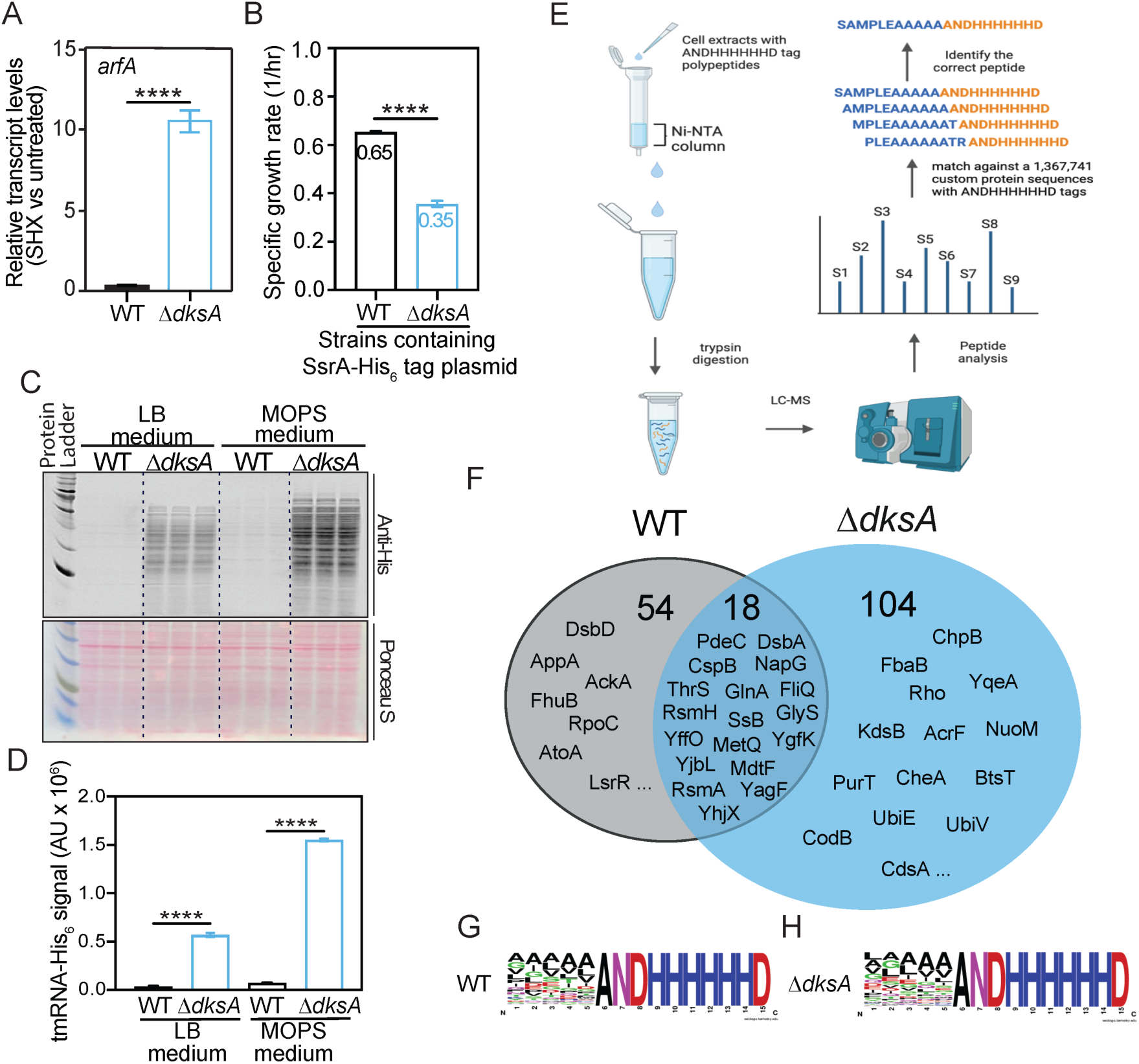
Quantification and Proteomic Identification of SsrA-tagging polypeptides in wild type and *dksA* mutant *E. coli*. (A) Δ*dksA* cells show increased expression of transcript encoding the alternative ribosome rescue protein ArfA following amino acid starvation induced by serine hydroxamate (SHX) treatment. (B) Growth rates of the WT and Δ*dksA* cells harboring the SsrA-His_6_ tag plasmid grown in MOPS-casamino acids-glycerol media. Growth curves used to calculate growth rates are shown in Figure S3. (C) Western blot of SsrA-His_6_-tagged polypeptides using an anti-His_6_ antibody in WT and Δ*dksA* cells grown in LB and MOPS-casamino acids-glycerol media. (D) Quantification of SsrA-His_6_ Western blot signals from (C). AU stands for arbitrary units. Error bars indicate standard errors of the mean from three biological replicates. ****: p < 0.0001 (unpaired Student’s t test). (E) Schematic overview of the LC-MS workflow used to identify ssrA-His6-tagged polypeptides. (F) Venn diagram showing the overlap between SsrA-His6-tagged peptides identified in WT and Δ*dksA* mutant cells. The diagram indicates the number of tagged peptides, including top candidate hits, that are unique to each strain background or shared between WT and Δ*dksA* cells. (G-H) Amino acid sequence signature at the C-terminal of tagged polypeptides from the LC-MS screen.

We then investigated whether SsrA tagging is elevated in Δ*dksA* mutant cells. To directly quantify SsrA tagging activity *in vivo*, we employed a plasmid expressing a *tmRNA* variant in which the C-terminal six codons in the SsrA tag were replaced with histidine codons, generating a SsrA-His_6_ fusion(49). This modification allows polypeptides synthesized by ribosomes stalled at the 3′ ends of mRNAs to receive an SsrA-His₆ tag, thereby evading degradation by the ClpXP pathway and enabling detection with an anti-His₆ antibody. We introduced this plasmid into strains retaining a wild-type chromosomal copy of *ssrA*, generating merodiploid strains for subsequent analyses. Retaining wild-type *ssrA* was necessary because we were unable to obtain viable Δ*dksA* Δ*ssrA* cells carrying the SsrA-His₆ plasmid. In LB medium, the wild-type and Δ*dksA* merodiploid strains carrying the SsrA-His₆ plasmid grew at rates of 1.23 h⁻¹ and 1.12 h⁻¹, respectively, both significantly slower than the corresponding strains expressing untagged SsrA (1.56 h⁻¹ and 1.46 h⁻¹, respectively; Table 2). In MOPS-casamino acids-glycerol medium, the growth defect associated with the SsrA-His₆ allele was substantially more pronounced. The wild-type merodiploid strain grew at 0.65 h⁻¹, whereas the Δ*dksA* merodiploid strain grew at only 0.36 h⁻¹, approximately half the growth rate of its wild-type counterpart (Fig. 3B, Table 2).

Using these merodiploid strains, we quantified SsrA-His₆-tagged proteins by Western blotting with an anti-His₆ antibody. Tagged proteins accumulated to significantly higher levels in Δ*dksA* cells than in wild-type cells in both LB medium and MOPS defined medium supplemented with 0.4% casamino acids (Fig. 3C, D), consistent with elevated engagement of the trans-translation pathway in the absence of DksA.

### Proteomic identification of SsrA-tagged polypeptides in *E. coli* wild-type and Δ*dksA* mutant

To identify SsrA-tagged polypeptides, SsrA-His₆-tagged proteins were enriched from wild-type and Δ*dksA* proteomes by Ni-NTA affinity chromatography and subsequently identified by LC-MS/MS analysis. Because the SsrA-His₆ tag is appended to polypeptides that can end at many possible positions within the coding sequence, conventional database searches cannot readily localize the tagging site. We therefore generated a custom *E. coli* proteome database that contains the SsrA-His₆ sequence at all possible tagging sites, allowing peptide-spectrum matches to be directly assigned to candidate tagging sites (Fig. 3E). Three independent biological replicates were analyzed for each genotype to increase sampling depth and expand coverage of SsrA-tagging events. Each biological replicate was analyzed in technical triplicate by LC-MS/MS to increase confidence in peptide identification and verify reproducibility of peptide detection. To minimize false-positive identifications arising from nonspecific binding to the Ni-NTA resin or endogenous histidine-rich proteins, only peptides with confidently assigned SsrA-tagging sites and unambiguous protein identities were retained for further analysis (see Materials and Method).

Using this approach, we identified multiple unambiguous SsrA-tagging events that were reproducible in technical replicates, with several targets detected repeatedly in independent biological replicates (Table S4). These include 72 distinct SsrA-tagged polypeptides in wild-type cells and 122 polypeptides in Δ*dksA* cells (Fig. 3F). Eighteen SsrA-tagged polypeptides were identified in both wild-type and Δ*dksA* cells, suggesting either that certain proteins are recurrent targets of SsrA-mediated tagging or that SsrA tagging contributes to the regulation of specific cellular functions. These shared targets participate in diverse biological processes, including DNA replication and repair (SSB, single-stranded DNA-binding protein), ribosome function (RsmA and RsmH, 16S rRNA methyltransferases), cyclic di-GMP signaling (PdeC, a c-di-GMP phosphodiesterase), RNA metabolism (CspB, an RNA chaperone), protein synthesis (ThrS and GlyS, aminoacyl-tRNA synthetases), flagellar assembly (FliQ, a component of the flagellar export apparatus), and nitrogen metabolism (GlnA, glutamine synthetase).

The Δ*dksA* mutant contained nearly twice as many genotype-specific tagged polypeptides as wild-type cells (104 in Δ*dksA* vs 54 in wild-type). This expansion in the diversity of tagged polypeptides, together with the strongly increased abundance of SsrA-tagged species observed by immunoblotting (Fig. 3C), indicates that loss of DksA increases not only the overall burden of incompletely translated polypeptides but also the range of proteins subject to SsrA-mediated quality control.

We examined the amino acid sequences immediately upstream of SsrA-tagging sites and observed weak enrichment of alanine, valine, leucine, and glycine (Fig. 3G, H). Most SsrA-tagging sites mapped to non-stop codons, consistent with release by the trans-translation ribosome rescue pathway. A small subset was tagged at or near stop codons. In wild-type cells, these proteins included CspB, YeaH, and YagF, whereas Δ*dksA* cells shared CspB and YagF and additionally exhibited stop-proximal tagging of ChpB, CheA, PbpG, and UbiV. Previous studies have suggested that inefficient stop codons or proline residues proximal to stop codons can impair translation termination and trigger trans-translation(50). However, neither feature was consistently observed among the stop-proximal tagging events identified in wild-type or Δ*dksA* cells.

### SsrA-tagged polypeptides exhibit mRNA signature for RNAP pausing and backtracking

Having examined the protein sequence context of SsrA-tagging sites, we next asked whether the underlying nucleic acid sequences associated with these events share common features. Because trans-translation is triggered by defective mRNAs, sequence motifs near tagging sites could provide clues to the molecular events that generate tmRNA substrates. We therefore compiled the nucleotide sequences flanking the SsrA-tagging sites identified in our proteomic dataset (Table S5) and searched for enriched motifs upstream or downstream of the tagged positions in wild-type and Δ*dksA* cells. In several cases, multiple tagging sites were identified close to the same coding sequence and shared nearly identical local sequence context. To avoid overrepresenting such loci during motif discovery, closely spaced tagging sites with overlapping sequence neighborhoods were consolidated into a single sequence window prior to analysis.

Using MEME Suite(51), we first searched for short sequence motifs (<20 nt) within the 180 nt sequence upstream of the tagging sites, similar to approaches used in *Caulobacter*(*52*). Whereas targets identified in wild-type cells exhibited only a weak, extended GC rich motif (Fig. S4A), targets from the *dksA* mutant displayed a highly enriched core motif, CTGG (Fig. 4A, Fig S4C). The CTGG core is preferentially flanked by G upstream (57.6%) and C or A downstream (41.5% for C, 33.1% for A), giving rise to GCTGGC (or GCTGGC/A). More strikingly, the motif showed a near-complete exclusion of C at the upstream position (99.2% non-C) and G at the downstream position (99.2% non-G), yielding the consensus sequence DCTGGH according to IUPAC nomenclature (53). Notably, nearly all SsrA-tagged proteins identified in the Δ*dksA* dataset contained this motif or a closely related sequence upstream of the tagging site (118/118). A weak CTGGC motif was enriched downstream of SsrA-tagging sites in both wild-type cells and the *dksA* mutant (Fig. S4B, D), although it was present for only a subset of tagged sites.

**Figure 4.**
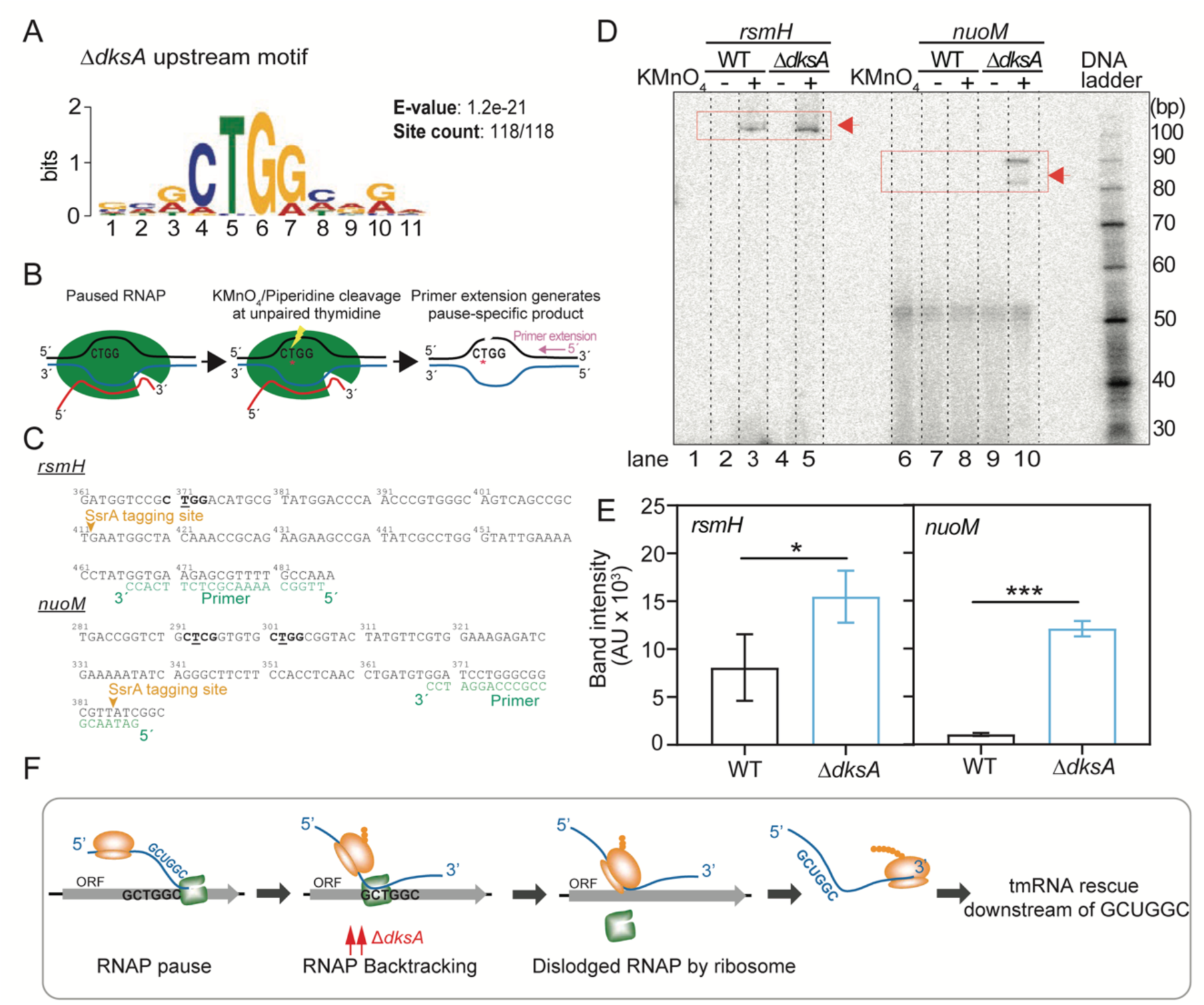
Motif analysis of SsrA-tagged transcripts implicates reduced transcription processivity in Δ*dksA* cells. (A) MEME (Multiple EM for Motif Elicitation) analysis of DNA sequences within 180 nt upstream of the tmRNA-His_6_ tagging sites identified in Δ*dksA* cells. The significance level (E-value) and the number of identified sites relative to the total input sequences are indicated. Closely spaced tagging sites sharing overlapping sequence context were consolidated prior to analysis, resulting in 118 nonredundant sequence windows derived from 122 tagging sites. (B) Schematic of the KMnO_4_ footprinting and primer-extension assay to detect transcriptional pause sites *in vivo*. (C) Sequences of the analyzed regions in the *rsmH* and *nuoM* genes associated with the SsrA-tags identified with proteomics (orange arrows). The G**C<u>T</u>GG**C motif predicted for RNAP pausing is bolded and T underlined. Nucleotide positions are shown relative to the annotated ATG start codon. Primers (green) are used for primer extension to detect pause-specific products. D) A representative primer-extension gel. Lanes 1 and 6: oligo-only controls. Red arrows: paused bands. (E) Quantification of paused-band intensity from (D). Error bars indicate the standard deviation from three biological replicates. (F) Working model of RNA polymerase (green) backtracking at GCTGGC sites and tmRNA-mediated rescue. mRNAs are shown in blue and ribosomes in orange. In Δ*dksA* cells, increased backtracking leads to prolonged RNAP arrest at GCTGGC-associated sites. Release of stalled transcription complexes may generate incomplete transcripts containing sequences downstream of the pause site but lacking a stop codon, thereby triggering tmRNA-mediated ribosome rescue and SsrA tagging of the nascent polypeptide.

Together, these results identify a strong association between trans-translation targets and the GCTGGC/A motif, but do not establish that the motif itself is sufficient to induce pausing. The motif shares a stretch of sequence identity with the *hisL* pause region (GCTGGA_G); however, the *hisL* pause signal is multipartite, involving a nascent RNA hairpin and additional sequence and spacing determinants that are not captured by this local resemblance (54). GCTGGC/A could therefore contribute to pausing in conjunction with surrounding sequence or RNA structure, or act indirectly through recruitment of an RNA- or DNA-binding factor that promotes RNAP pausing, ribosome stalling, or both. These observations prompted us to test whether sites containing GCTGGC/A exhibit RNAP pausing *in vivo* and could thereby contribute to the trans-translation events observed in Δ*dksA* cells.

### Transcription pausing at GCTGGC upstream of SsrA tagging in Δ*dksA* cells

To directly test the relationship between GCTGGC motifs and transcriptional pausing, we performed *in vivo* potassium permanganate (KMnO₄) footprinting coupled with primer extension analysis (Fig. 4B) at two representative loci, *rsmH* and *nuoM*, in wild-type and Δ*dksA* cells. These genes were selected based on their robust SsrA-tagging events (Fig. 3F, Table S4) and upstream GCTGGC-containing sequences (Fig. 4C).

At *rsmH*, pause-associated bands were detected in both wild-type and Δ*dksA* cells (Fig. 4D). Primer extension localized these bands to a region encompassing the CTGG motif, in agreement with the LC-MS identification of an SsrA-tagging site downstream of the motif (Fig. 4C). Importantly, the pause signal was substantially stronger in the Δ*dksA* mutant, indicating increased RNAP pausing in the absence of DksA (Fig. 4E). At *nuoM*, two pause-associated signals were detected only in Δ*dksA* cells and were absent in the wild type (Fig. 4D, E), consistent with the exclusive detection of SsrA-tagged NuoM peptides in Δ*dksA*. Together, these results demonstrate that loss of DksA enhances RNAP pausing at GCTGGC-associated loci and support a role for DksA in suppressing pause-prone transcription complexes.

These findings provide direct evidence that GCTGGC-associated sequences function as transcriptional pause sites and support a model in which RNAP backtracking in Δ*dksA* mutant increases the likelihood of premature release of transcription complexes. This would generate truncated mRNAs lacking stop codons, thereby triggering tmRNA-mediated ribosome rescue and SsrA tagging of the associated nascent polypeptides (Fig. 4F).

## Discussion

DksA is essential for bacterial transcription reprograming during acute starvation(5, 12). Here we discovered that DksA also serves important quality control functions by coordinating transcription with other central dogma processes. In the absence of DksA, cells rely heavily on multiple mechanisms to maintain the quality of replication, transcription, translation and cell envelope integrity. Notably, deletion of genes involved in trans-translation-mediated protein quality control exhibits strong synthetic sickness with *dksA*. Consistent with this relationship, proteomic analyses revealed increased accumulation of SsrA-tagged polypeptides in the Δ*dksA* mutant, which are associated with an upstream GCTGGC motif linked to enhanced transcriptional stalling. Together, our study highlights DksA’s contribution to transcriptional processivity and supports a physiological role for trans-translation in safeguarding the proteome when transcription elongation is disrupted.

### DksA and genome maintenance

Our Tn-seq analysis identified synthetic interactions between *dksA* and genome maintenance factors, supporting the notion that DksA is a key player in protecting genome integrity. DksA prevents transcription elongation complex from interfering with DNA replication during amino acid starvation by interacting with RNAP secondary channel(5), and facilitates the clearance of transcription elongation complexes stalled on pre-existing DNA lesions caused by genotoxic agents, thus allowing DNA repair and replication restart(6, 7, 55). In addition, DksA is critical for chromosome integrity in the context of replication-transcription conflict exacerbated by the compromised functionality of replication clamp loader HolC(4). In the absence of *dksA*, stalled transcription elongation complexes form a formidable block to DNA replication upon amino acid starvation, resulting in replication arrests and a 100-fold increase in SOS response(5). In rich medium, the SOS response in *dksA* mutant is elevated by 2-fold compared to wild type cells, suggesting modest DNA damage(5). The DNA damage may render the DNA repair genes such as *uup* (36) and *recT* important for fitness of *dksA* mutant, explaining the synthetic genetic interactions. The synthetic interactions of *dksA* with the nucleoid-associated genes *maoP* and *slmA* further support the role of DksA in facilitating chromosome organization and segregation. *slmA* is required to coordinate cell division with nucleoid segregation during DNA damage(41); thus, its absence in *dksA* mutant may lead to inappropriate cell division over damaged DNA and the demise of genome integrity.

### DksA and transcription processivity

Our Tn-seq analysis also identified a synergistic genetic interaction between *dksA* and *greA*, indicating an increased requirement for GreA in the absence of DksA under the conditions examined. This finding extends previous evidence for functional overlap between these factors. GreA overproduction suppressed the minimal-medium growth defect of a *dksA* mutant (56) and rescued the replication defect of Δ*dksA* cells during amino acid starvation (5). GreA binds in the secondary channel of backtracked RNAP and stimulates transcript cleavage, restoring the RNA 3′ end to the active site and allowing elongation to resume (33, 34, 57).

Previous genomic and biochemical studies provide a basis for interpreting this interaction in terms of transcription elongation (13). DksA is detected throughout transcription units, with an occupancy profile resembling that of RNAP rather than the initiation factor σ⁷⁰, consistent with its association with elongating complexes. Loss of *dksA* shifted RNAP occupancy toward promoter-proximal regions and reduced relative polymerase progression across most analyzed transcription units even in the absence of starvation. This defect persisted among transcription units with similar promoter σ⁷⁰ occupancy in wild-type and Δ*dksA* cells, suggesting that it extends beyond transcription initiation. Together with *in vitro* analyses (16), these findings support a role for DksA in regulating transcription elongation, although steady-state RNAP occupancy measurements cannot distinguish increased pausing or arrest from premature termination.

Genetic interactions with RNAP variants further connect DksA function to transcriptional pausing and elongation. The pause-prone allele *rpoB8* (Q513P) showed a strong synthetic interaction with Δ*dksA*, whereas the reduced-pausing allele *rpoB2* (H526Y) and the fast-elongating allele *rpoB3595* (S522F) suppressed the replication-arrest phenotype of Δ*dksA* cells (5). These observations, together with our Tn-seq result, are consistent with an increased requirement for mechanisms that maintain or restore productive elongation when DksA is absent. They do not, however, establish that DksA directly prevents backtracking or that GreA compensates for all consequences of DksA loss.

The functional relationship between DksA and GreA also depends on physiological context. Both factors have been implicated in promoting transcription accuracy (15, 58), although a contribution of DksA to fidelity has not been detected in an *in vivo* genomic study (59). Their synergistic phenotypes support overlapping protective functions during nutrient limitation (5). At pre-existing DNA lesions, however, they can exert opposing effects because DksA limits GreA access to the RNAP secondary channel (7, 55). Thus, our findings support a context-dependent functional overlap between DksA and GreA, rather than an identical mechanism or universal redundancy between the two factors.

*dksA* also showed a synergistic genetic interaction with *rfaH*, which encodes a transcription antitermination factor that promotes processive transcription of a subset of long operons, including the LPS core biosynthesis operon. Two nonexclusive models could explain this interaction. First, loss of DksA may sensitize cells to reductions in LPS synthesis caused by *rfaH* deletion. Second, DksA and RfaH may make complementary contributions to transcriptional processivity at the long LPS biosynthesis operon. In the Δ*dksA* single mutant, we did not find enrichment of SsrA-tagging events in the LPS operon, nor did we observe evidence for localized transcriptional defects within these genes. These observations argue against the long LPS operon itself serving as a major source of trans-translation substrates in the absence of DksA. Instead, the genetic interaction is more likely to reflect the physiological consequences of impaired LPS biogenesis.

### DksA and cell envelope integrity

The genetic interaction between *dksA* and LPS core pathway and other cell envelope biogenesis genes can be explained by several alternative hypotheses. First, the compromised LPS core pathway may lead to dysregulation of DNA replication initiation. There is a connection between phosphorylation of LPS inner core and DNA replication initiation, discovered in the background of *seqA* mutant with strong over-initiation phenotypes(60). Therefore, the synthetic sickness can result from elevated replication stress in LPS core mutants and *dksA* mutant’s failure to mitigate replication stress. Second, as DksA is a global regulator affecting gene expression(42), the LPS core may be related to cell envelope integrity, loss of which may exacerbate *dksA* mutant’s dysregulation of gene expression, ultimately leading to cell growth defect. Finally, because DksA promotes transcription processivity of many genes, including those encoding transmembrane or secreted proteins, it is conceivable that loss of DksA may result in stalled transcription complex on transmembrane protein encoding operons that are partially translated and inserted into the membrane, thus topologically linked to cell envelope through transertion (61–63), posing a difficulty to cell cycle progression. Future work will be required to differentiate these possibilities.

### DksA, translation, and protein quality control

Among the genetic interactions identified in our screen, those involving the trans-translation and protein quality-control machinery were particularly intriguing and therefore selected for further investigation. In addition to the validated interactions with *ssrA, smpB, clpX,* and *clpP*, we detected significant depletion of insertions in *sspB* (log2FC = 1.47, p = 0.02), which encodes the adaptor that delivers SsrA-tagged proteins to ClpXP (31), and in the upstream gene *sspA* (64) (log2FC = 4.44, p = 0.04) (Table S1). Although the apparent interaction between *sspA* and *dksA* may result from polarity on downstream *sspB* expression, *sspA* has also been implicated in the DNA damage response(65), raising the possibility of an independent functional relationship with *dksA*.

These genetic interactions suggest that cells lacking DksA experience elevated proteostatic stress and become unusually dependent on ribosome rescue and degradation of aberrant translation products. This interpretation is consistent with the model that DksA suppresses RNAP backtracking during transcription elongation (5, 13). In the absence of DksA, stalled transcription elongation complexes are expected to accumulate, increasing the production of truncated transcripts lacking stop codons. Ribosomes translating these incomplete mRNAs would stall at their 3′ ends and require rescue by the tmRNA-SmpB pathway, which subsequently directs the resulting incomplete polypeptides to ClpXP for degradation. Loss of both DksA and these quality-control pathways would therefore be expected to exacerbate the accumulation of stalled ribosomes and potentially toxic truncated proteins.

Consistent with this model, Δ*dksA* cells exhibited increased SsrA tagging across the proteome (Fig 3C). This finding extends a previous observation that Δ*dksA* mutants display a 2- to 3-fold increase in SsrA tagging following induction of DNA-protein crosslinks by 5-azacytidine (aza-C) (66), a condition known to impede transcription elongation. Together, these results support the idea that loss of DksA promotes transcriptional stress that is transmitted to the translational machinery through increased formation of incomplete transcripts.

Because DksA is a global transcription factor, we cannot exclude indirect effects arising from altered transcription initiation, including at ribosomal RNA promoters (9). In addition, proteomic profiling of ClpXP substrates by using a non-proteolytic ClpP^trap^ mutation identified DksA as a substrate of ClpXP, indicating a physical interaction between the proteins(67). Although less likely, we cannot rule out the possibility that DksA serves as an alternative ClpXP adaptor in the ribosome rescue pathway.

### Trans-translation acts broadly across the *E. coli* proteome

Trans-translation is a major ribosome rescue pathway, yet surprisingly few tmRNA-tagged proteins have been identified in *E. coli*, despite the system having been first discovered in this organism(49). In *Caulobacter crescentus*, tmRNA-tagged proteomes consist of at least 73 polypeptides(52). By combining SsrA-His₆ tagging with LC-MS/MS, we identified nearly 200 SsrA-tagged polypeptides in *E. coli*, substantially expanding the known repertoire of tmRNA substrates. Although this dataset is unsaturated, several observations support its biological relevance.

Many tagging sites were reproducibly detected across independent biological replicates, 18 tagged proteins were shared between wild-type and Δ*dksA* cells, and several tagging sites matched those identified previously by 2D-gel analysis(49). In addition, our dataset showed little overlap with a proteomic survey of ClpXP substrates obtained in a strain defective for tmRNA-mediated degradation(67), supporting the specificity of our approach for identifying SsrA-tagged proteins rather than the broader pool of non-SsrA-tagged ClpXP substrates.

The identified targets participate in diverse cellular processes, including DNA metabolism, protein synthesis and quality control, central metabolism, and cell envelope biogenesis. As observed in *C. crescentus*(*52*), these findings suggest that trans-translation acts broadly across essential cellular pathways. Some tagging events may serve regulatory functions, whereas others likely represent quality-control responses to translation on defective mRNAs. Several proteins were tagged at or near their stop codons, consistent with previous observations (49) and implying that trans-translation might contribute to post-transcriptional regulation through targeted proteolysis. Notably, the toxin ChpB was reproducibly SsrA-tagged immediately upstream of its stop codon in all Δ*dksA* replicates (Fig. S5, Table S4), raising the possibility that trans-translation contributes to regulation of this toxin through targeted degradation. Most tagging sites, particularly in the Δ*dksA* mutant, occurred within open reading frames, consistent with a primary role for tmRNA in the quality control of truncated proteins produced from incomplete mRNA templates. Together, these findings substantially expand the known *E. coli* SsrA-tagged proteome and highlight the diverse roles of trans-translation in both gene regulation and protein quality control.

### RNAP stalling at GCTGGC sequences is associated with tmRNA-mediated ribosome rescue

The most unexpected result of our proteomic analysis was the remarkable sequence specificity of trans-translation targets in Δ*dksA* cells. Although tmRNA-mediated rescue is generally viewed as a broad quality-control pathway, every unambiguous tagging site identified in Δ*dksA* cells associated with a GCTGGC motif or a closely related sequence (Fig. 4A). This striking enrichment revealed a previously unrecognized sequence signature associated with tmRNA-mediated ribosome rescue.

Consistent with this observation, potassium permanganate footprinting at two representative loci revealed RNAP pausing near the motif, and pausing was substantially enhanced in Δ*dksA* cells. These findings suggest that GCTGGC is part of a broader sequence context that promotes RNAP stalling or backtracking. The strong enrichment of this motif among trans-translation targets in Δ*dksA* cells indicates that loss of DksA exposes a stalling signature that is normally suppressed or masked in wild-type cells. Whether this effect reflects a direct role of DksA in transcription elongation, indirect effects on translation and ribosome biogenesis, or a combination of both remains unclear. Regardless of the underlying mechanism, the common outcome is enhanced RNAP pausing at GCTGGC-associated sites in the absence of DksA.

Notably, GCTGGC resembles GCTGCC, a recently described consensus associated with the promoter-proximal "super pause" of human RNA polymerase II (68). The two motifs were identified using distinct experimental approaches, and whether they promote pausing through related mechanisms remains unknown.

The close association between GCTGGC motifs and tmRNA-tagging sites suggests that RNAP stalling at these sequences contributes to the generation of incomplete mRNAs that subsequently trigger trans-translation. We propose that stalling or backtracking near the GCTGGC motif increases the likelihood of transcription complex collapse or removal, resulting in release of transcripts that lack stop codons and therefore require rescue by the tmRNA pathway. When RNAP backtracks, the 3′ end of the nascent RNA is extruded through the secondary channel, extending the transcript beyond the RNAP active site by the backtracked distance. If a backtracked complex is removed before transcript cleavage and transcription can resume, the released RNA would retain sequence downstream of the pause site, and SsrA tagging would be expected downstream of the motif, near the original transcript 3′ end. This prediction is consistent with the tagging sites detected tens to more than one hundred nucleotides downstream of the motif in Δ*dksA* cells (Fig 4F). Alternatively, GreA/GreB-stimulated cleavage of the extruded RNA would generate a new transcript 3′ end upstream of the pause site. Similarly, exonucleolytic processing of a released transcript by enzymes such as RNase II (Rnb) could further shorten the RNA from its 3′ end. In either case, ribosomes translating these truncated transcripts would encounter a stop-codon-deficient 3′ end upstream of the motif, leading to SsrA tagging upstream of the pause site (Fig. S6). Backtracked complexes can be removed through a variety of mechanisms, including collision with a trailing ribosome, encounter with the replisome, or Rho-dependent processes (69–71), although the pathway responsible for generating these transcripts remains unknown. Distinguishing among these possibilities will require direct mapping of transcript 3′ ends and RNAP pause sites at tagged loci in Δ*dksA* and related mutants.

More broadly, our findings reveal a functional connection between DksA and trans-translation, highlighting the close coupling between transcriptome and proteome integrity. While the sequence-specific pausing associated with GCTGGC motifs is consistent with a role for DksA in preventing transcriptional stalling, DksA is also a global regulator of gene expression and growth, including the control of ribosomal RNA transcription and ribosome biogenesis. Consequently, the elevated dependence of Δ*dksA* cells on ribosome rescue and protein quality-control pathways may arise from a combination of effects on transcription elongation, translational capacity, and cellular physiology. Regardless of the underlying mechanism, the synthetic interactions between *dksA* and multiple quality-control pathways suggest that bacterial cells rely on overlapping fail-safe systems to maintain gene-expression fidelity. The sensitivity of Δ*dksA* mutants to inhibitors of translation, DNA replication, and cell-wall synthesis (72) is consistent with this view and raises the possibility that disruption of DksA-dependent regulatory networks could be exploited to enhance antimicrobial activity.

## Materials and Methods

### Strains and growth conditions

All *E. coli* strains used are derivatives of MG1655 and are listed in Table 3. Deletion mutants were constructed by P1 phage transduction from the Keio collection(73). Unless indicated, cells were grown at 37°C with vigorous shaking at 220 rpm. Strains were grown in LB medium, or MOPS medium supplemented with 0.4% glycerol and 0.4% Casamino acids. The MOPS medium is prepared from the Teknova MOPS medium kit and contained 40 mM MOPS, 4 mM tricine, 0.01 mM iron sulfate, 9.5 mM ammonium chloride, 0.276 mM potassium sulfate, 0.5 µM calcium chloride, 0.525 mM magnesium chloride, 50 mM sodium chloride, 1.32 mM potassium phosphate dibasic, and trace metals. The pH of the medium was adjusted to approximately 7.0.

**Table 3.**
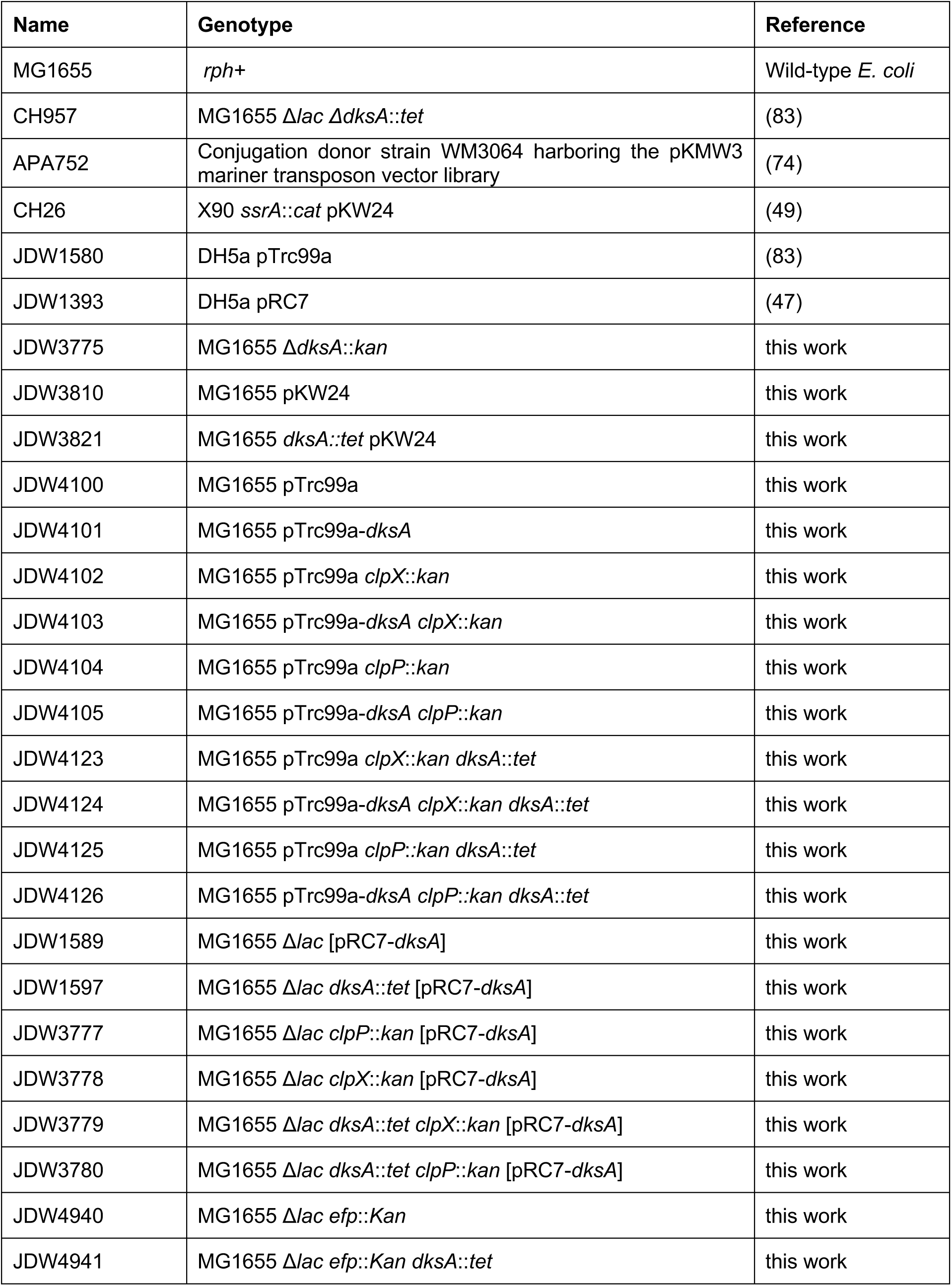
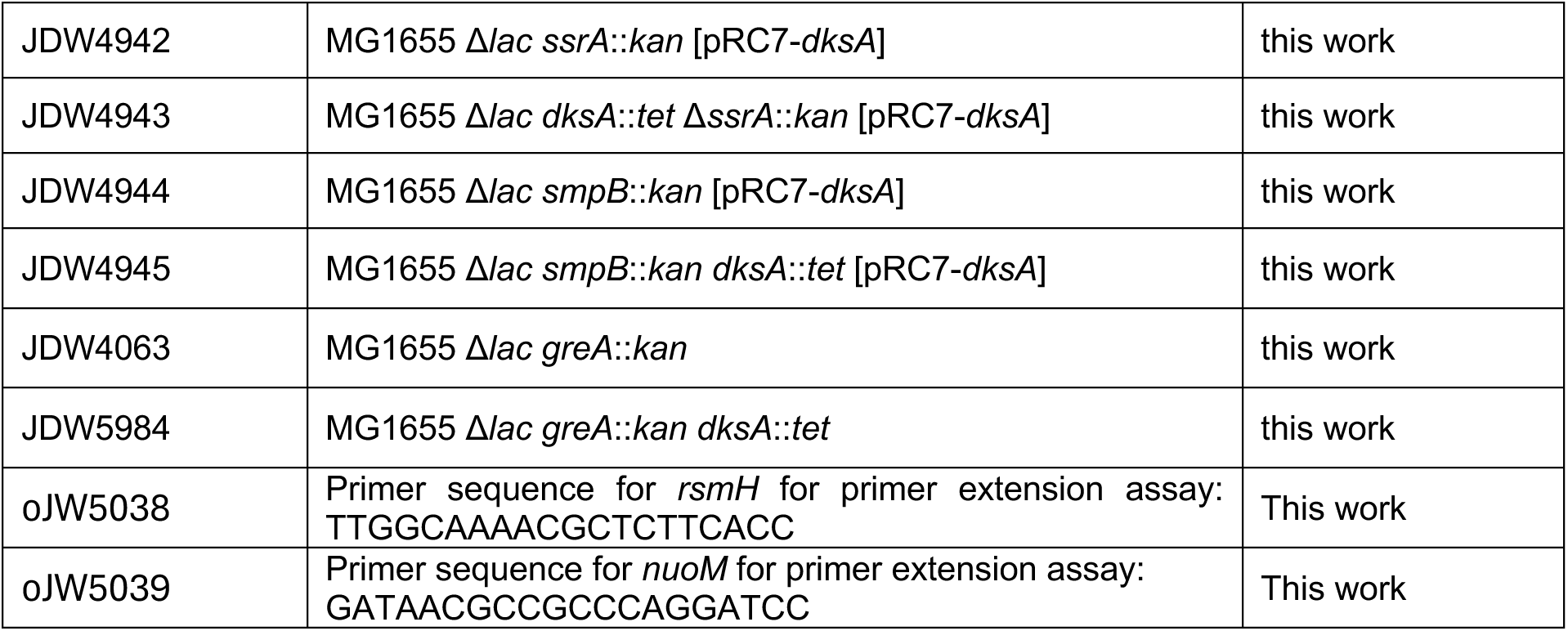
Strains, primers, and plasmids used in this study.

### Quantification of genetic interactions

Genetic interactions were quantified using a multiplicative fitness model based on growth rates measured in MOPS casamino acids-glycerol medium or LB. Expected fitness of double mutants was calculated as the product of the relative fitness values of the corresponding single mutants. Relative fitness was defined as growth rate normalized to the WT strain. Genetic interaction scores were calculated as the difference between observed and expected double-mutant fitness. Negative scores were interpreted as synthetic growth defects, whereas positive scores indicated alleviating or suppressive interactions. For example, for Δ*ssrA* and ΔdksA single mutants, the relative growth rates are 0.88 and 0.67 respectively, yielding an expected double-mutant growth rate of 0.59 (0.88 × 0.67). The observed growth rate of the Δ*ssrA*Δ*dksA* double mutant is 0.22, resulting in a genetic interaction score (ε) of -0.37 (0.22 - 0.59), indicative of a strong synthetic growth defect.

### Blue-white sectoring assay

Blue-white sectoring assay was performed as described in Bernhardt et al (47) with minor modification. *lac*-minus MG1655 and its Δ*dksA*, Δ*clpX*, Δ*clpP*, Δ*ssrA*, Δ*smpB*, Δ*dksA*Δ*clpX,* Δ*dksA*Δ*clpP,* Δ*dksA*Δ*ssrA*, or Δ*dksA*Δ*smpB* mutants containing the unstable plasmid pRC7-*dksA* were grown in LB supplemented with 1 mM IPTG overnight. The overnight cultures were serially diluted and plated on LB agar containing 40 µg/mL X-gal and 1 mM IPTG, followed by 30°C incubation overnight. The formation of white or blue colonies was enumerated by colony counting.

### Transposon-sequencing

#### Generating Transposon Library

We created transposon libraries via conjugations of a donor plasmid into wild-type and Δ*dksA* cells to reach coverages of ∼100K unique transposon insertion sites across genome, using a protocol adapted from(74). We conjugated into strains MG1655 (wild type) and JDW618 (*dksA* mutant) with WM3064 harboring the pKMW3 *mariner* transposon vector library (APA752). We combined 1:4 ratio of mid log ∼0.6 OD donor and acceptor cells and APA752, conjugated them for 12 h at 37°C on 0.45-µm nitrocellulose filters (Millipore) overlaid on LB agar plates containing DAP, and plated the resuspended cells on LB plates with 50 µg/ml kanamycin to select for mutants. After overnight growth at 37°C, we scraped the kanamycin-resistant colonies into LB, determined the OD_600_ of the mixture, and diluted the mutant library back to a starting OD_600_ of 0.2 in 250 ml of LB with 50 µg/ml kanamycin. We grew the diluted mutant library at 37°C to a final OD_600_ of 1.0, added glycerol to a final volume of 20%, made multiple 1-ml −80°C freezer stocks.

#### Sequencing library construction

Cell pellets were collected and genomic DNA isolated with the DNeasy kit (Qiagen). The DNA was fragmented with sonication to an average size of 500 bp and processed with NEB Next DNA Library preparation kit for Illumina (NEB), according to the protocols recommended by the manufacturer. The sequencing libraries were constructed following the precise procedure described in (74). The Tn-seq libraries were paired end sequenced (2 × 150 bp) on an Illumina MiSeq using the MiSeq reagent kit v2.

#### Sequencing and Bioinformatic analysis of transposon library

Sequencing reads were pre-processed to trim mariner transposon sequence (GACTTATCAGCCAACCTGT) from the 5′ end of read one (R1) using cutadapt (75). Untrimmed reads were discarded so that only reads derived from transposon insertion events were retained for downstream analysis. In a second trimming step, we removed Illumina sequencing adapters (AGATCGGAAGAGC) from the 3′ end of R1 and the transposon sequence (ACAGGTTGGCTGATAAGTCCCC) from the 3′ end of read two (R2).

Trimmed reads were aligned to the *E. coli* MG1655 reference chromosome (NC_000913.3) using Bowtie2 (v2.3.4.1) (76) with the options -X 2000 -q -p 5 –phred33 –dovetail. The alignment start of R1 from each fragment was used to identify the transposon insertion sites. We used DESeq2 package in R (77) to obtain empirical and shrunken estimates of the log_2_(fold-change) in insertion abundance in wild type cells relative to Δ*dksA* cells. The p-values were adjusted using the Benjamini-Hochberg procedure (78) to control the false discovery rate. The analysis code is available at https://github.com/jwschroeder3/onder_tnseq_analysis. Volcano plot is generated by VolcaNoseR (https://huygens.science.uva.nl/VolcaNoseR/) (79).

### Western Blot

Wild-type and Δ*dksA* cells carrying the pKW24 plasmid were cultured in either LB or MOPS medium supplemented with 0.4% casamino acids and 0.4% glycerol at 37°C with shaking. The cultures were grown to an OD_600_ of approximately 0.8 and harvested by centrifugation. The cells were then washed with 1× PBS and lysed using a buffer containing 10 mM Tris-HCl (pH 7), 10 mM EDTA, and 1 mg/ml lysozyme, followed by brief sonication. Protein concentration was determined using the Bradford assay kit (Bio-Rad). Thirty micrograms of total cellular protein from each sample were separated by SDS-PAGE, transferred to a nitrocellulose membrane (Amersham Protran), and stained with Ponceau S to assess protein transfer and equal loading. Immunoblotting was performed using a mouse anti-penta-His monoclonal antibody, followed by an IRDye® 800CW goat anti-mouse IgG1-specific secondary antibody. Membranes were scanned using an Odyssey scanner, and band intensity was quantified with ImageJ software.

### LC-MS Proteomic of the SsrA-tagged polypeptides

#### Sample collection, purification and digestion

Cells were transformed with pKW24 containing tmRNA-his6(49). 1-liter cultures were grown in MOPS defined media supplemented with 0.4% casamino acids to OD_600_ ∼ 0.8, harvested by centrifugation and resuspended in 5 ml of L8 buffer (100 mM NaH_2_PO_4_,10 mM Tris·HCl, pH 8.0,150 mM NaCl,1 mM PMSF, 20 mM imidazole/8 M urea) per gram of wet weight, lysed by stirring for 1 hour, followed by sonication. The lysate was cleared by centrifugation at 10,000 × *g* for 30 min, and the supernatant was added to 5 ml of Ni-NTA resin (Qiagen, Valencia, CA) equilibrated in L8 buffer. After mixing for 1 hour, the resin was washed sequentially with 200 ml each of L8, L6, L4, L2, and L0 buffer (L buffer containing 8, 6, 4, 2, or 0 M urea, respectively), and bound protein, enriched with SsrA-His_6_ tagged polypeptides, was eluted with 10 ml of L0 buffer containing 500 mM imidazole. Samples were then buffer exchanged using spin columns and L0 buffer to remove imidazole, following the procedures in(52).

Protein samples were reduced with 10 mM dithiothreitol (DTT) for 30 min at room temperature and alkylated with 50 mM iodoacetamide for another 30 min in dark before quenched with DTT. Proteins were then precipitated with 80% (v/v) cold acetone (-20°C) overnight. Samples were centrifuged at 14,000 x *g* for 15 min. The supernatant was discarded, and the pellet was washed with cold acetone and air-dried at room temperature. Pellets were resolubilized in 8 M urea, 50 mM Tris-HCl, pH 8.0 and diluted with 50 mM Tris-HCl, pH 8.0, to a final urea concentration below 1 M. Proteins were digested overnight at 37 °C with Trypsin/Lys-C mix (Promega) at 50:1 protein:enzyme ratio (w/w). Digestion was quenched with 1% TFA (final pH < 2), and peptides were desalted on Sep-Pak C18 cartridges (Waters). Peptide concentration was measured with the Quantitative Colorimetric Peptide Assay (Thermo Fisher).

#### LC-MS Data Acquisition

Peptides were analyzed on an Orbitrap Fusion Lumos Tribrid mass spectrometer (Thermo) coupled to a Dionex UltiMate 3000 UPLC system. Each sample was dissolved in 3% ACN, 0.1% formic acid in water before loaded onto a 75 μm inner diameter homemade microcapillary column which is packed with 18 cm of Bridged Ethylene Hybrid C18 particles (1.7 μm, 130 Å, Waters) and fabricated with an integrated emitter tip. Mobile phase A was composed of water and 0.1% FA while mobile phase B was composed of ACN and 0.1% FA. LC separation was achieved across a 100-min gradient elution of 3% to 30% mobile phase B at a flow rate of 300 nL/min. Survey scans of peptide precursors from 200 to 1500 m/z were performed at a resolving power of 60k (at m/z 200) with an AGC target of 2 × 10^5^ and maximum injection time of 100 ms. For stepped HCD method, precursors were selected for fragmentation for the top 20 ions with a stepped normalized collision energy of 27, 30 and 33. MS2 acquisition was performed with an isolation window of 1.6 Da, a resolving power of 30k, an AGC target of 5 × 10^4^, a maximum injection time of 54 ms, and a lower mass limit of 120 m/z. Precursors were subject to dynamic exclusion for 45 s with a 10 ppm tolerance. Each sample was acquired in technical triplicates.

#### Bioinformatic mapping of LC-MS hits to polypeptide sequences in E. coli database

Because incorporation of the SsrA-His₆ tag (ANDHHHHHHD) can occur at many positions within a protein, the tagging site cannot be specified *a priori*, making construction of a concise search database impractical. To address this challenge, we generated a custom *E. coli* proteome database containing the SsrA-His₆ sequence inserted at every possible position within each protein of the reviewed UniProt *E. coli* proteome. Briefly, for each protein, amino acids were sequentially removed from the C terminus and the SsrA-His₆ sequence was inserted before the next residue, generating a unique database entry for every possible tagging position. This brute-force strategy expanded the original database from 4,359 proteins to 1,367,741 custom tagged protein sequences, providing a comprehensive search space for identification of SsrA-tagged peptides. Additional details, code, and examples are provided in Table S3 and at https://github.com/grahamdelafield/Custom_Fasta.

Three independent biological replicates were analyzed for both wild-type and Δ*dksA* strains to capture biological variation. Each biological replicate was analyzed in technical triplicate by LC-MS/MS to increase confidence in peptide identification and verify consistent peptide detection. Raw files were searched against the custom database using MaxQuant (version 1.5.2.8). Trypsin/P was specified as the protease, with up to three missed cleavages allowed. Carbamidomethylation of cysteine was set as a fixed modification, and methionine oxidation was included as a variable modification. All other parameters were left at default settings. Search results were filtered to a 1% false discovery rate (FDR) at both the peptide and protein levels. Reverse matches and potential contaminant hits were removed, and at least one unique peptide per protein was required for confident protein identification.

Searching against the custom database enabled peptide-spectrum matches (PSMs) to be mapped directly to candidate SsrA-tagging positions. Confidence in site assignment was based on standard identification criteria, including peptide- and protein-level FDR filtering, removal of reverse and contaminant hits, unique peptide assignment, and support from multiple PSMs. Technical replicate analyses provided an additional measure of confidence by verifying consistent peptide detection across independent LC-MS/MS runs. For each identified tagged peptide, Table S3 reports the number of supporting PSMs and its occurrence in individual LC-MS/MS files. The manuscript focuses on unambiguous tagging events in which the tagged peptide uniquely identifies both the tagged protein and the tagging position. Ambiguous assignments were retained in Table S3 but excluded from downstream mechanistic analyses.

#### mRNA sequence analysis of LC-MS proteomic data

For the unique SsrA-tagged polypeptides identified by LC-MS (72 in wild type and 122 in *dksA* mutant), the DNA sequence for the mRNA 180nt upstream or downstream of the tagging sites were extracted. If start codon or stop codon is within this 180nt sequence, non-coding sequence was excluded. These sequences were submitted to the MEME Suite 5.5.9 (Motif-based sequence analysis tools, https://meme-suite.org/meme/tools/meme) for Motif Discovery analysis. Expected motif is specified to be 6∼20nt long, on the coding strand. The sequence logo, E-value (the statistical significance of the motif), and the site number (number of sites contributing to the construction of the motif) of the most statistically significant motif were shown. The detailed list is in Table S5.

### KMnO_4_ footprinting *in vivo* and primer extension

Wild type and Δ*dksA* cells were grown in MOPS-defined medium supplemented with 0.4% casamino acids and 0.4% glycerol, at 37°C with vigorous shaking until OD_600_ of 0.4–0.6. To detect RNAP pause sites, the KMnO₄ footprinting and primer extension assay was performed as described (80) with modifications. 10 ml of the culture was transferred to a test tube containing KMnO₄, resulting in a final concentration of 1.5 mM of KMnO₄, and shaken for 1 minute at 37°C. KMnO₄ oxidizes unpaired thymines, including those in the transcription bubble of RNAP complexes. The reaction was quenched by transferring the cells to 10 ml of ice-cold STE buffer (50 mM Tris-HCl [pH 8.0], 100 mM NaCl, 1 mM EDTA, and 150 mM β-mercaptoethanol). The cells were then harvested by centrifugation at 4°C for 5 minutes, and the pellet was washed twice with ice-cold STE buffer without β-mercaptoethanol, followed by two washes with Tris-EDTA buffer to remove residual KMnO₄ and quenching agents. Genomic DNA was subsequently extracted following the protocol provided in the Promega Wizard® Genomic DNA Purification Kit. The purified DNA was then treated with an equal volume of 1 M piperidine (final concentration of 0.5 M) at 90°C for 30 minutes to cleave DNA at sites of thymine oxidation. Finally, piperidine was removed by ethanol precipitation, followed by two to three washes with 70% ethanol to remove residual piperidine before primer extension. The DNA pellet was subsequently resuspended in nuclease-free water.

Primer extension analysis was carried out using two different primers, each located downstream of the GCTGGC motif across two distinct genes (*rsmH*, *nuoM*,), to validate the transcription pausing motif identified through LC-MS data. The oligos were end-labeled with [γ-32P]-ATP (Perkin Elmer) and T4 polynucleotide kinase (New England Biolabs), then purified using MicroSpin G-25 columns (GE Healthcare). A total of 1 nM of labeled oligonucleotide was used for the extension with 6 µg of genomic DNA (gDNA). The extension reactions were performed in a final volume of 20 µl, with dNTPs added to a final concentration of 100 µM and 1 Unit of Taq DNA Polymerase (New England Biolabs). Reactions were cycled for 15 cycles (95°C 30 sec, 59°C 30 sec, 72°C for 30 sec), with an initial denaturation at 95°C for 5 minutes. After cycling, 2X formamide stop solution was added to the reaction mixture and incubated at 95°C for 10 minutes. Aliquots of the extension products were then loaded onto a 6% Urea-PAGE gel for analysis visualized and quantified using a phosphor imager (Typhoon) and ImageJ software.

## Data availability

*E. coli* database used for database searching was downloaded from UniProt (https://www.uniprot.org/).

Raw sequencing data for Tn-seq have been deposited in the Sequence Read Archive (SRA) under project accession number PRJNA1114749 and sample accession numbers SAMN41494423, SAMN41494424, SAMN41494425, SAMN41494426. (http://www.ncbi.nlm.nih.gov/bioproject/1114749).

For anonymous access to peer reviewers please use the following link: https://dataview.ncbi.nlm.nih.gov/object/PRJNA1114749?reviewer=9unrjvg31ob4qacfj7sal85p92

The mass spectrometry proteomics data have been deposited to the ProteomeXchange (81) Consortium via the PRIDE (82) partner repository with the dataset identifier PXD052322. For anonymous access to peer-reviewers please use the following account information: Username, Password: pVEs3PxFdZPi (https://www.ebi.ac.uk/pride/login). Public release of the data will be made on time for online publication of the paper.

## Acknowledgments

We would like to thank Adam Deutschbauer for the strain APA752, Christopher Hayes for the pKW22 plasmid, David Ruskin and Tom Bernhardt for plasmid pRC7. We thank Carol Gross, Rick Gourse and Aude Trinquier for comments and critical reading of the manuscript. This work is supported, in part, by a T32GM7133-41 and Wisconsin Graduate Student Fellowship (to LO), NIH public service grants R35GM127088 (to JDW), R01AG052324 (to LL), R01AG078794 (to LL), and R01DK071801 (to LL). HHMI Faculty Scholar Grant (to JDW), and start-up funds from the University of Illinois at Urbana-Champaign (to YZ). The mass spectrometers were acquired using NIH shared instrument grants S10OD028473, S10RR029531, and S10OD025084. Figure schematics were created with BioRender.com.

## Author Contributions

L.M.O. performed Tn-seq, SsrA-His6 purification, and mass spec sample collection. L.M.O and A.K. performed growth curves, Western blot, and strain constructions. A.K. performed in vivo RNA polymerase pause analyses. B.W. and L.L. performed the mass spec experiments and analyses, YZ, JWS and JDW performed the Tn-seq and LC-MS bioinformatic analyses. L.M.O, AK, DKF and S.D performed the growth curves and colony sectoring. L.M.O, A.K., Y.Z., and J.D.W wrote the paper.

## Supplemental Figures

**Figure S1.**
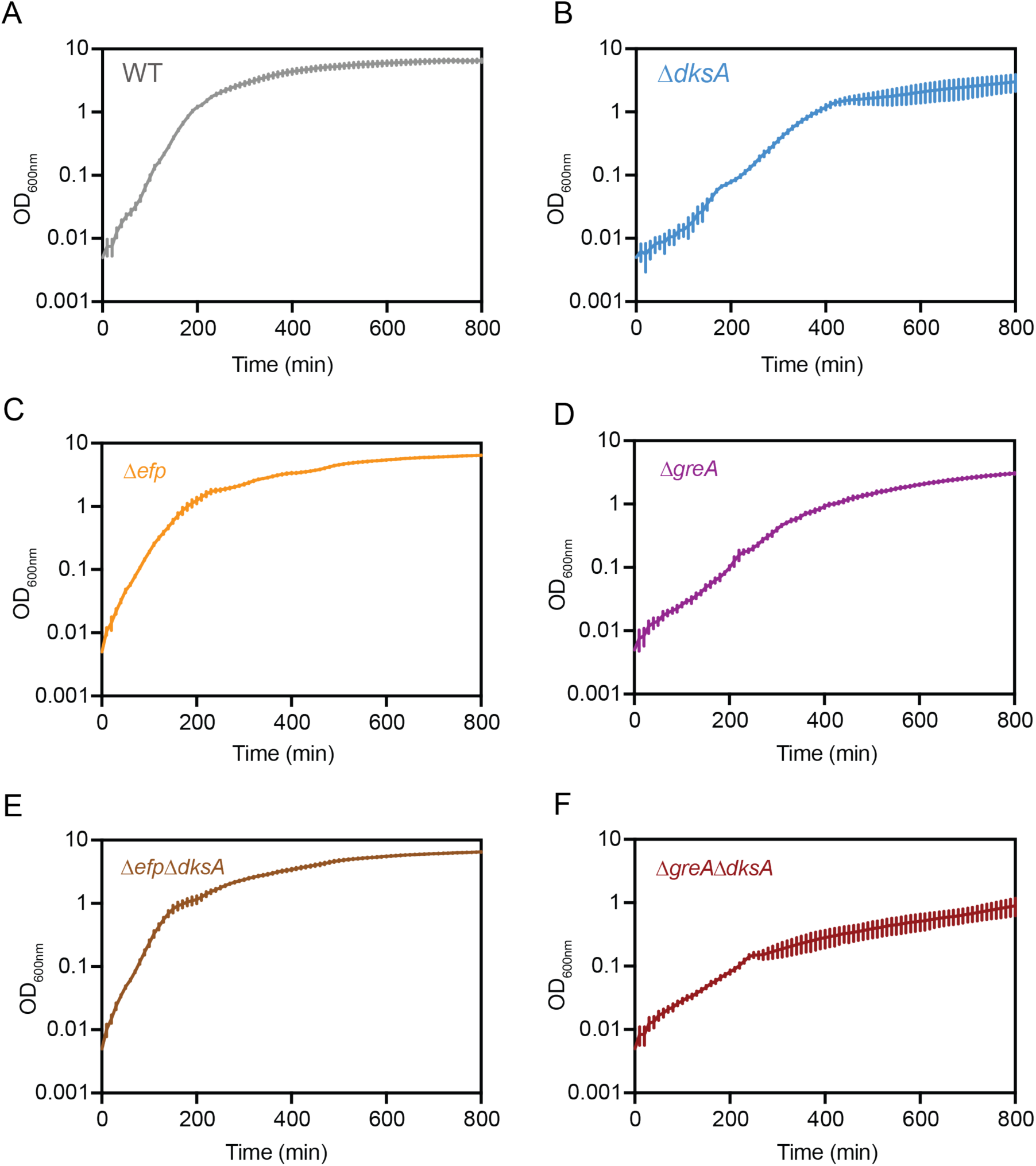
Growth curves used to calculate growth rates in Figure 1F and 1G. Growth curves of WT, Δ*dksA*, Δ*efp*, Δ*greA*, Δ*efpΔdksA* and Δ*greAΔdksA* mutant strains of *E. coli* in MOPS casamino acids glycerol medium. Error bars indicate the standard deviation from at least three biological replicates.

**Figure S2.**
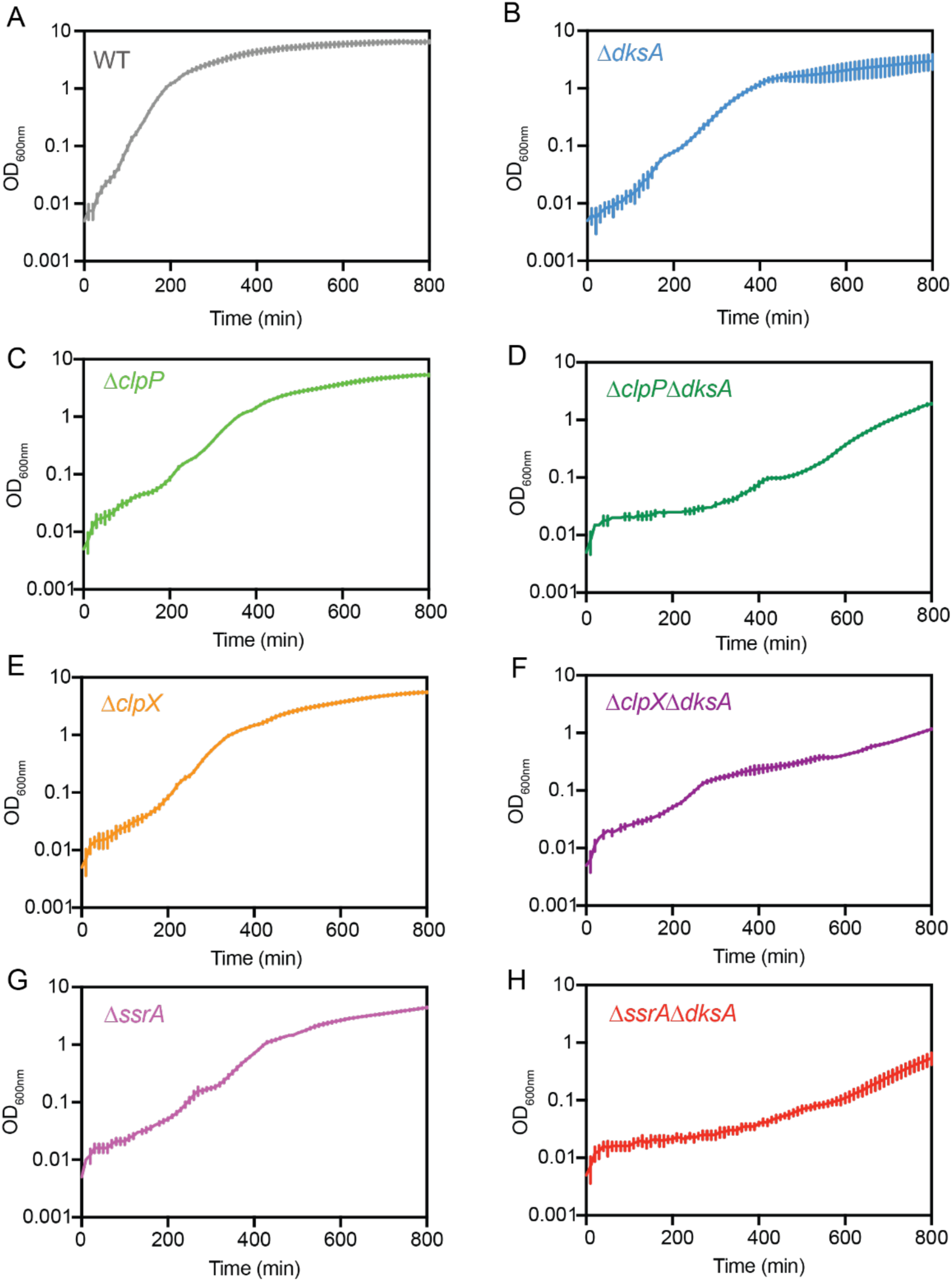
Growth curves used to calculate growth rates in Figure 2C. Growth curves of WT, Δ*dksA*, Δ*clpP*, Δ*clpX*, Δ*ssrA*, Δ*clpP*Δ*dksA*, Δ*clpX*Δ*dksA* and Δ*ssrA*Δ*dksA* mutant strains of *E. coli* were measured in MOPS casamino acids glycerol medium. Error bars indicate the standard deviation from at least three biological replicates.

**Figure S3.**
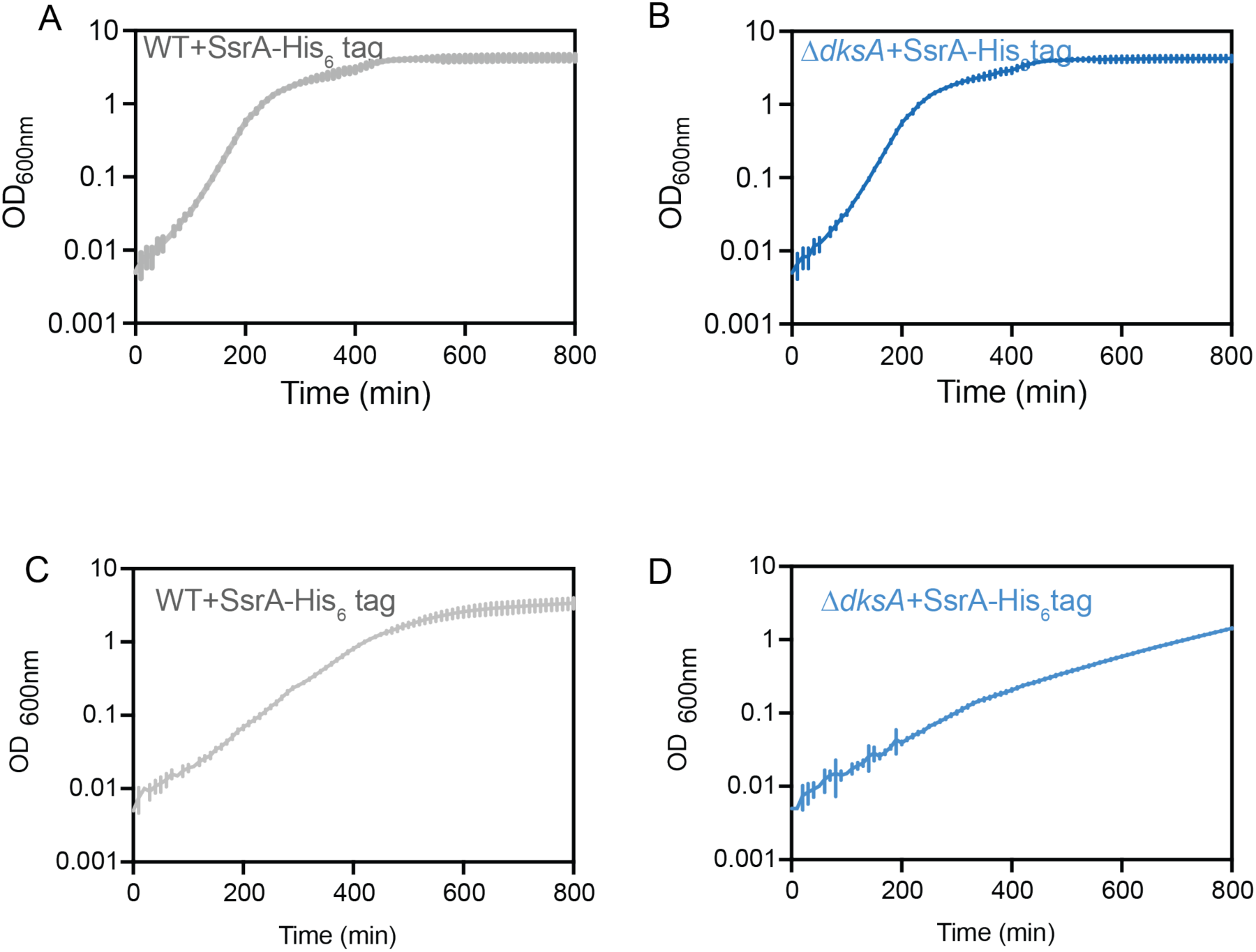
Growth curves of WT and Δ*dksA* strains harboring the ssrA-His_6_ tagging plasmid. Growth of WT (A-C) and Δ*dksA* (B-D) strains carrying the ssrA-His_6_ tag plasmid was monitored over time to assess whether the tagging plasmid affected strain growth in LB (A-B) and MOPS casamino acids glycerol medium (C-D). Error bars indicate the standard deviation from at least three biological replicates.

**Figure S4.**
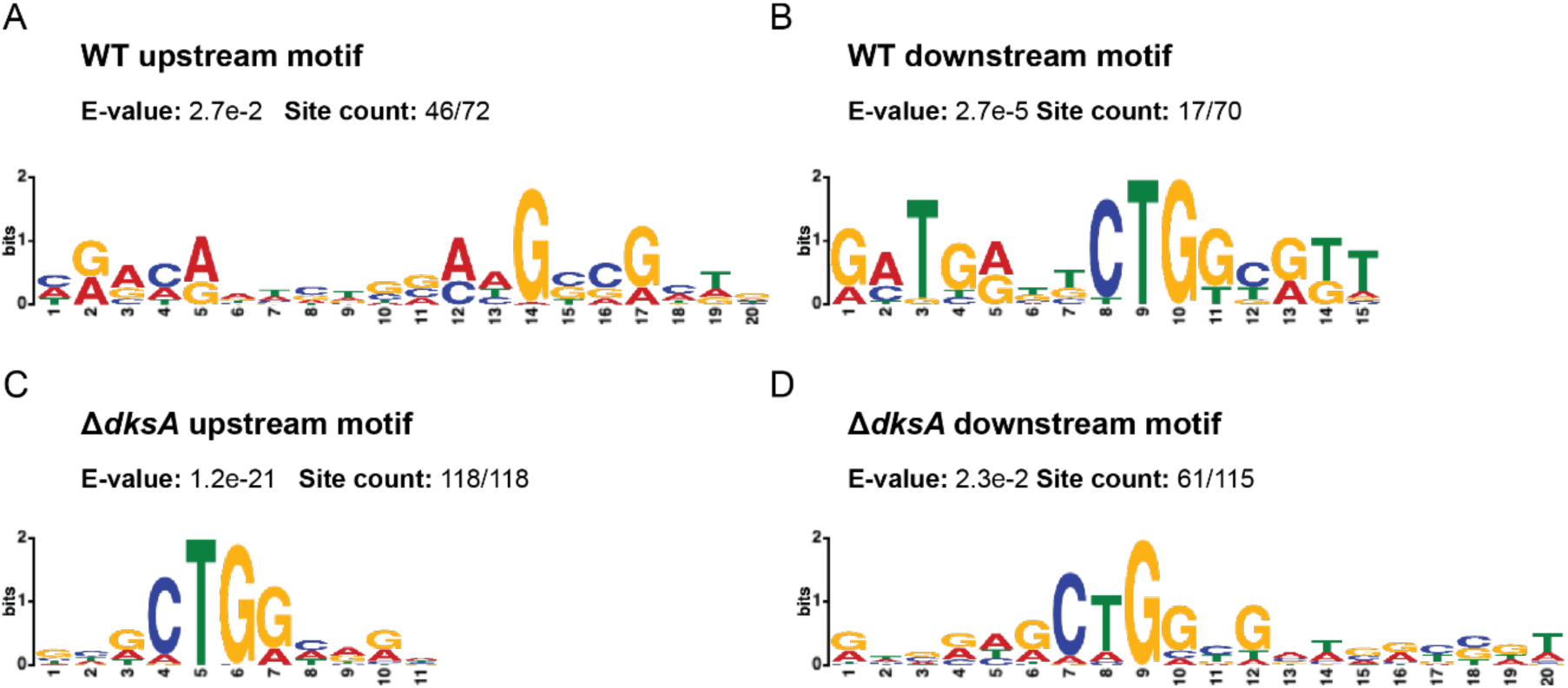
Motif analysis of SsrA-tagged transcripts implicates reduced transcription processivity in Δ*dksA* cells. MEME (Multiple Em for Motif Elicitation) analysis of DNA sequences within 180nt upstream (A and C) or downstream (B and D) of the tmRNA-his_6_ tagging site in WT or Δ*dksA* mutant cells. Closely spaced tagging sites sharing overlapping sequence context were consolidated prior to analysis. Significance level (E-value) and number of sites identified relative to the total input sequences are shown.

**Figure S5.**
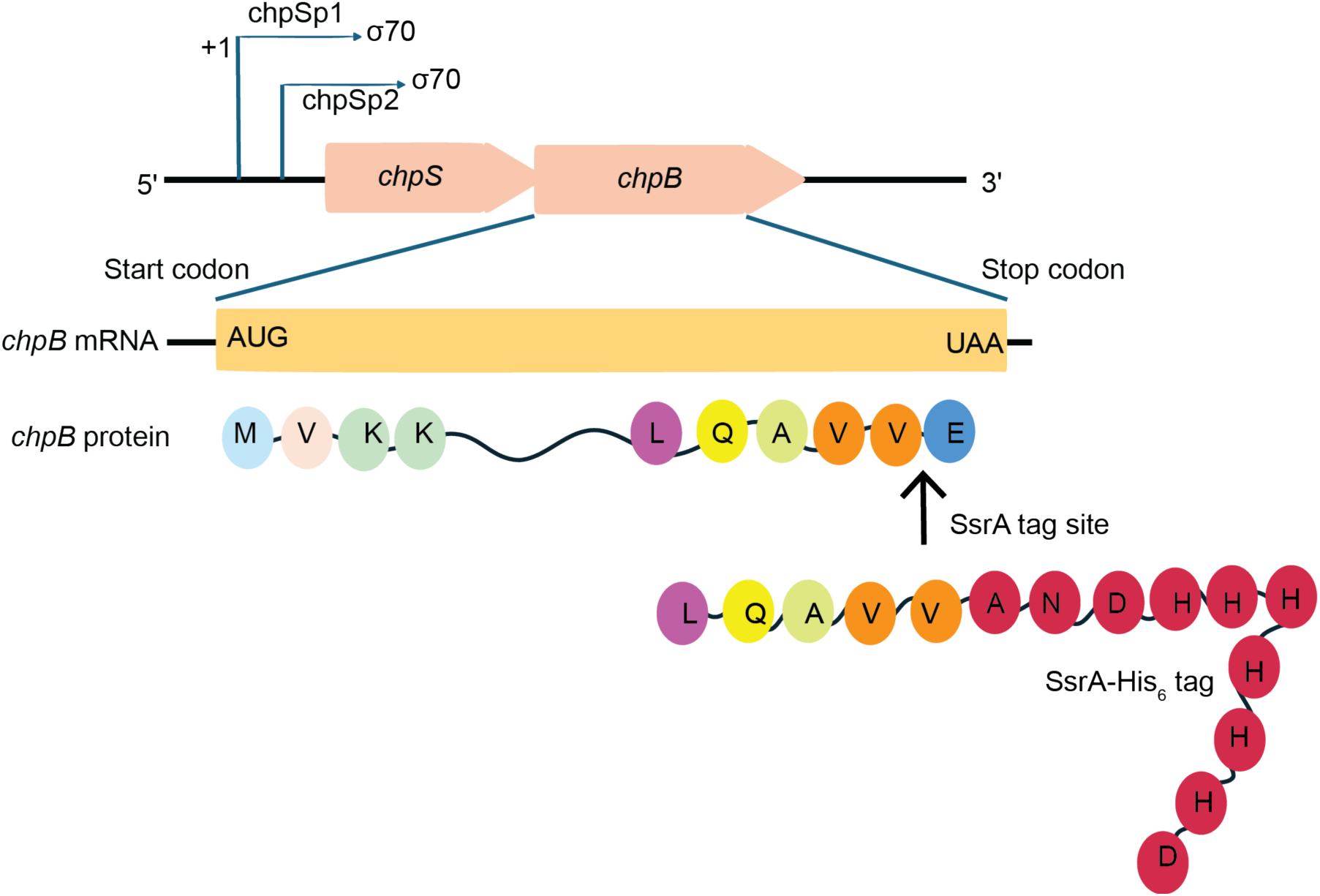
*chpS–chpB* operon structure depicting the SsrA-tagging. Schematic of the *chpS–chpB* operon showing the direction of transcription. The mRNA coding region extends from AUG to UAA (start and stop codons), and the corresponding amino-acid sequence is shown below. The C-terminal SsrA tag site is highlighted and marked with an arrow.

**Figure S6.**
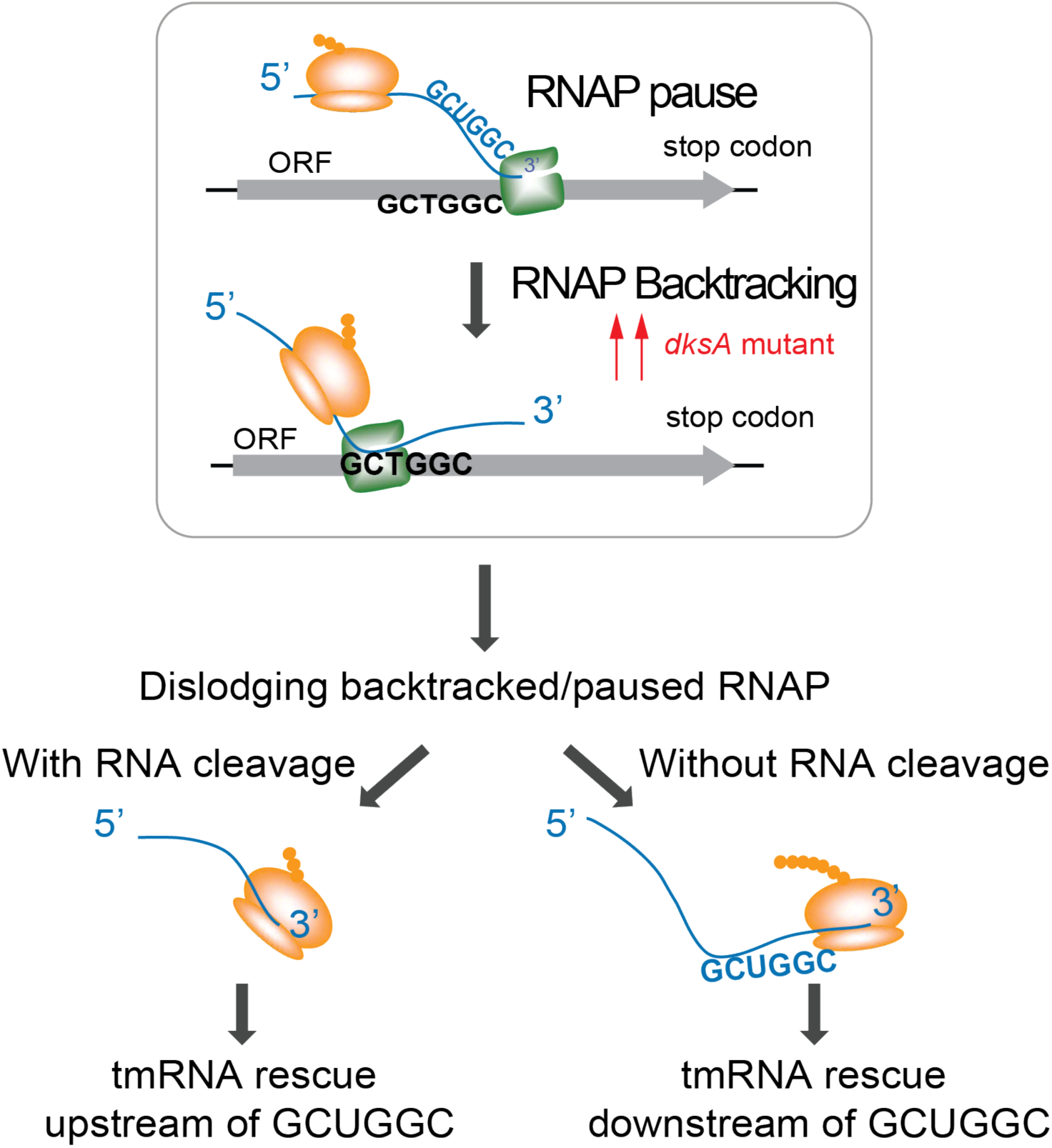
Model illustrating how reduced transcription processivity may affect translation quality control. The GCTGGC motif may stabilize transcription elongation complexes, allowing RNAP to pause at the GCTGGC motif directly or to pause elsewhere and become stabilized at GCTGGC after backtracking. In WT cells, RNAP backtracking is largely prevented by DksA or resolved by GreA, allowing normal transcription and translation. In Δ*dksA* cells, RNAP pausing and backtracking are globally enhanced, leading to widespread stalled transcription elongation complexes and impaired reactivation. Dislodging of these stalled complexes, either by the ribosome or other factors such as Rho, may generate mRNAs with premature 3’ ends requiring tmRNA-mediated rescue, resulting in SsrA-tagged polypeptides downstream of GCUGGC.

